# Serum-Derived DNA Methylation-Based Liquid Biopsy Supports Classification Across Multiple Central Nervous System Tumor Types

**DOI:** 10.64898/2026.12.18.775168

**Authors:** Bogdan Done, Grayson A. Herrgott, James Snyder, Christopher L.E. Powell, Bartow Thomas, Kevin Nelson, Laura Hasselbach, Rehnuma Newaz, Kelly M. Tundo, Iryna Krokhmal, Frank Hertel, Anna Golebiewska, Antonio Iavarone, Clemens Oliver Hanemann, Ana C deCarvalho, Jack P. Rock, Ian Y. Lee, Tobias Walbert, Brain Liquid Biopsy Consortium, Ana Valeria Castro, Houtan Noushmehr

**Affiliations:** Department of Neurosurgery, Hermelin Brain Tumor Center, Henry Ford Health+Michigan State University, Detroit, MI, USA; Department of Neurosurgery, Omics Laboratory, Henry Ford Health+Michigan State University, Detroit, MI, USA; College of Human Medicine, Michigan State University, E. Lansing, MI, USA; Department of Pathology, Henry Ford Health+Michigan State University, Detroit, MI, USA; NORLUX Neuro-Oncology Laboratory, Department of Cancer Research, Luxembourg Institute of Health, L-1210 Luxembourg, Luxembourg; Centre Hospitalier de Luxembourg, L-1526 Luxembourg, Luxembourg; Miller School of Medicine, University of Miami, Miami, FL, USA; Peninsula Medical School, University of Plymouth, Plymouth, UK

## Abstract

**Introduction:** Central nervous system (CNS) tumors encompass biologically diverse entities that may share clinical, imaging, and histopathological features, posing diagnostic challenges with important implications for patient care. Tissue-based DNA methylation profiling has improved molecular classification of CNS tumors; however, whether analogous information can be recovered from circulating cfDNA remains an area of active investigation. In this study, we developed a serum-based DNA methylation classifier to discriminate multiple CNS tumor types and evaluated whether liquid biopsy-derived methylation signatures capture biologically meaningful tumor-associated information.

**Methods:** Genome-wide DNA methylation profiling was performed on serum-derived liquid biopsy (LB) samples (Infinium MethylationEPIC v1.0) from patients with CNS tumor classes, including glioma (n=109), meningioma (n=81), ependymoma (n=23), and pituitary tumors (n=14), representing biologically distinct CNS tumor entities selected based on sufficient sample availability in our institutional tumor bank to support classifier development. A 4-class random forest classifier was developed using tumor-specific differentially methylated probes and evaluated through repeated stratified 5-fold cross-validation. A 5-class classifier incorporating controls from healthy individuals and non-CNS tumor categories was similarly assessed. The cross-specimen generalizability of the resulting 200-CpG LB signature was evaluated by training a separate classifier in an independent tumor tissue cohort following cross-platform harmonization. Biological relevance of the resulting methylation signatures was explored through pathway enrichment analysis, integration of methylation and gene expression using ELMER to identify candidate regulatory CpG-gene relationships, and methylation-based deconvolution to estimate tumor- and non-tumor-derived cfDNA contributions.

**Results:** The 4-class LB classifier achieved a median accuracy of 90.3% over 100 repeats of 5-fold cross-validation (IQR: 89.9-90.7; median Cohen’s κ: 0.844), demonstrating tumor-specific methylation signatures can be detected in blood samples from patients with CNS tumors. Application of the resulting 200-CpG LB signature to an independent tumor tissue cohort showed clear separation of the four tumor classes, and a separate classifier trained using these features achieved high classification performance (accuracy = 96.6%, κ = 0.949), supporting the biological relevance and generalizability of the LB signature. The clinically oriented 5-class comprehensive model, incorporating controls and non-primary CNS tumors, achieved a median accuracy of 90.7% (IQR: 90.5-91.1; median κ: 0.859) across repeated stratified 5-fold cross-validation. Gene set enrichment analysis demonstrated that genes linked to the methylation signature were enriched in biologically relevant cancer- and CNS-associated pathways.

**Conclusion:** Serum cfDNA methylation profiling supported simultaneous classification of multiple CNS tumor types and captured tumor-associated DNA methylation signatures that were concordant with independent tissue-based patterns. These findings demonstrate that circulating cfDNA contains sufficient tumor-associated DNA methylation information to enable multiclass molecular classification and establish a foundation for the continued development of liquid biopsy as a complementary, noninvasive approach for CNS tumor classification.

## Introduction

Central nervous system (CNS) tumors comprise approximately 100 distinct entities [1], many of which present overlapping clinical, imaging, and pathological features, making accurate diagnosis both challenging and critical for optimal patient management and treatment [2]. Although histopathological evaluation remains an important component of the standard diagnostic protocol for CNS tumors, diagnostic uncertainty can persist in morphologically ambiguous cases [2–4], potentially affecting therapeutic decisions and related outcomes.

In recent years, DNA methylation profiling of tumor tissue has emerged as a transformative tool for the classification of CNS tumors [2, 5–7], offering a higher degree of diagnostic precision compared to traditional histopathological methods [4]. Methylation profiling addresses some limitations of traditional pathological assessments by providing molecular information which reflects cell-of-origin and tumor-associated specific biological programs [2, 6, 8, 9]. Leveraging these tumor-associated methylation patterns, machine-learning algorithms have enabled comprehensive categorization of CNS tumors across a wide range of entities and age groups. Their implementation in routine clinical practice has demonstrated considerable utility as an objective diagnostic tool for resolving challenging cases, prompting revision of the initial diagnosis in up to 12% of cases [2]. Moreover, DNA methylation profiling enables inference of copy-number alterations, and incorporation of these estimates into diagnostic workflows has further refined tumor classification and improved diagnostic confidence [5].

Extending these molecular insights beyond tissue-based diagnostics, liquid biopsy (LB) has emerged as a promising noninvasive approach for CNS tumor classification and management. By analyzing circulating cell-free DNA (cfDNA), including circulating tumor DNA (ctDNA), in blood or cerebrospinal fluid, LB offers a complementary molecular approach when tissue acquisition is challenging, carries substantial risk, or repeated tissue sampling is impractical [10–13]. This is particularly relevant for CNS tumors, where surgical access may be limited and improved presurgical molecular characterization could inform clinical decision-making regarding nonsurgical management or surgical approach [14]. Reflecting this emerging clinical role, the 2026 NCCN CNS Cancers guidelines recognize CSF sampling, including consideration of CSF tumor-derived DNA testing, as an adjunctive diagnostic approach for high-grade glioma or glioblastoma when direct tissue sampling is not feasible [15].

The feasibility of methylation-based LB has been established through complementary analytical platforms and blood-derived specimens. Initial studies using cell-free methylated DNA immunoprecipitation followed by sequencing (cfMeDIP-seq [16]) demonstrated that plasma-derived methylation profiles could sensitively detect and distinguish clinically relevant intracranial tumors, including gliomas, brain metastases, hemangiopericytomas, and glioneuronal tumors [11, 17]. In parallel, array-based methylation profiling using Infinium MethylationEPIC BeadChips showed that tumor-associated methylation signatures could also be recovered from serum cfDNA. Sabedot et al. first demonstrated accurate serum-based detection of gliomas [18], followed by Herrgott et al., who extended this approach to meningiomas and pituitary tumors [19, 20]. Despite differences in methylation-profiling approach (regional enrichment with cfMeDIP-seq versus direct measurement of predefined CpG sites with Infinium methylation arrays) and specimen type (plasma versus serum), these studies consistently demonstrated that circulating cfDNA retains tumor-specific methylation information suitable for molecular classification. Collectively, they establish DNA methylation as a robust and versatile liquid biopsy molecular modality for CNS tumors and provide the foundation for developing more comprehensive classification frameworks [21].

Despite the encouraging performance of existing methylation-based liquid biopsy classification approaches, current studies have largely focused on binary or one-versus-rest classification of individual CNS tumor entities using either plasma cfMeDIP-seq [11] or EPIC array profiling of plasma or serum cfDNA [19]. Consequently, the feasibility of multiclass molecular classification across diverse CNS tumors using circulating DNA remains insufficiently explored. To address this gap, we developed a unified serum-based DNA methylation classifier using Infinium MethylationEPIC arrays to distinguish multiple CNS tumor types from circulating cfDNA. We also assessed the generalizability of the resulting methylation signature in an independent tumor tissue cohort and explored its biological relevance through pathway enrichment and integrative methylation-gene association analyses.

## Methods

### 1. Study Cohorts and Data Sources

#### Patient Cohorts

Patient tumor samples and clinical data were obtained from the Hermelin Brain Tumor Bank (HBTC) at Henry Ford Health (HFH), Detroit, Michigan, USA, following written informed consent and approval by the institutional review board (IRB#12490, #12684). Samples were selected based on the availability of stored serum or plasma and corresponding clinical data.

Internal HBTC serum samples representing multiple CNS tumor types were organized into progressively expanded cohort configurations for classifier development and evaluation. The 4-class cohort included ependymal (n = 23), glioma (n = 109), meningioma (n = 81), and pituitary tumors (n = 14), representing the most prevalent tumor types in the dataset. The 6-class cohort expanded this framework by adding haematopoietic (n = 15) and Schwann cell tumors (n = 20; schwannoma, n = 14; neurofibroma, n = 6), used here as a study-defined label for Schwann cell-lineage tumors. Additional cohort configurations were generated to evaluate broader diagnostic classification. The 5-class cohort retained glioma, meningioma, and pituitary tumors as individual groups, combined ependymal, haematopoietic, and Schwann cell tumors into an “Other CNS Tumors” category, and grouped non-CNS tumors and non-tumor controls into a “Control” category. The 7-class cohort further refined glioma classification by separating Glioblastoma, Glioma IDH-mutant, and Other Glioma into distinct subgroups. In this model, the “Glioma” class label denotes IDH-mutant glioma. Demographic and clinicopathologic characteristics of all cohorts are summarized in Tables 1 and 2. These study-defined tumor categories were informed by the Heidelberg DNA methylation-class framework, but were shaped by the available liquid-biopsy cohort and therefore do not represent a one-to-one correspondence with Heidelberg methylation classes or WHO diagnostic entities.

**Table 1.** Demographic and clinicopathologic characteristics of the Henry Ford Health cohort.

|  | **Ependymal (n=23)** |  | **Glioma (n=109)** |  | **Meningioma (n=81)** |  | **Pituitary Tumor (n=14)** |  | **Haematopoietic (n=15)** |  | **Schwann (n=20)** |  |
|  | **n** | **%** | **n** | **%** | **n** | **%** | **n** | **%** | **n** | **%** | **n** | **%** |
|---|---|---|---|---|---|---|---|---|---|---|---|---|
| **Sex** |  |  |  |  |  |  |  |  |  |  |  |  |
| Male | 9 | 39 | 35 | 32 | 38 | 47 | 7 | 50 | 6 | 40 | 8 | 40 |
| Female | 14 | 61 | 19 | 17 | 43 | 53 | 5 | 36 | 9 | 60 | 12 | 60 |
| Unknown | 0 | 0 | 55 | 50 | 0 | 0 | 2 | 14 | 0 | 0 | 0 | 0 |
| **Ethnicity** |  |  |  |  |  |  |  |  |  |  |  |  |
| White | 20 | 87 | 42 | 39 | 46 | 57 | 6 | 43 | 10 | 67 | 18 | 90 |
| Black or African American | 3 | 13 | 10 | 9 | 10 | 12 | 1 | 7 | 3 | 20 | 2 | 10 |
| Hispanic | 0 | 0 | 1 | 1 | 1 | 1 | 0 | 0 | 0 | 0 | 0 | 0 |
| Asian | 0 | 0 | 0 | 0 | 1 | 1 | 0 | 0 | 2 | 13 | 0 | 0 |
| Arabic | 0 | 0 | 0 | 0 | 2 | 2 | 1 | 7 | 0 | 0 | 0 | 0 |
| Other | 0 | 0 | 1 | 1 | 1 | 1 | 0 | 0 | 0 | 0 | 0 | 0 |
| Unknown | 0 | 0 | 55 | 50 | 20 | 25 | 6 | 43 | 0 | 0 | 0 | 0 |
| **Age at Diagnosis (yrs)** |  |  |  |  |  |  |  |  |  |  |  |  |
| <45 | 12 | 52 | 18 | 17 | 17 | 21 | 2 | 14 | 0 | 0 | 10 | 50 |
| 45-59 | 7 | 30 | 15 | 14 | 22 | 27 | 5 | 36 | 3 | 20 | 4 | 20 |
| 60-75 | 4 | 17 | 16 | 15 | 37 | 46 | 5 | 36 | 9 | 60 | 6 | 30 |
| >75 | 0 | 0 | 5 | 5 | 5 | 6 | 2 | 14 | 3 | 20 | 0 | 0 |
| Unknown | 0 | 0 | 55 | 50 | 0 | 0 | 0 | 0 | 0 | 0 | 0 | 0 |
| **Time of Sample Collection** |  |  |  |  |  |  |  |  |  |  |  |  |
| Primary | 14 | 61 | 48 | 44 | 53 | 65 | 14 | 100 | 14 | 93 | 17 | 85 |
| Recurrence | 8 | 35 | 55 | 50 | 28 | 35 | 0 | 0 | 1 | 7 | 2 | 10 |
| Follow-Up | 0 | 0 | 6 | 6 | 0 | 0 | 0 | 0 | 0 | 0 | 0 | 0 |
| Unknown | 1 | 4 | 0 | 0 | 0 | 0 | 0 | 0 | 0 | 0 | 1 | 5 |
| **WHO Grade** |  |  |  |  |  |  |  |  |  |  |  |  |
| I | 6 | 26 | 0 | 0 | 41 | 51 | 0 | 0 | 1 | 7 | 4 | 20 |
| II | 9 | 39 | 7 | 6 | 31 | 38 | 0 | 0 | 0 | 0 | 1 | 5 |
| III | 4 | 17 | 6 | 6 | 9 | 11 | 0 | 0 | 0 | 0 | 1 | 5 |
| IV | 0 | 0 | 77 | 71 | 0 | 0 | 0 | 0 | 1 | 7 | 0 | 0 |
| Unknown | 4 | 17 | 19 | 17 | 0 | 0 | 14 | 100 | 13 | 87 | 14 | 70 |
| **Vital Status** |  |  |  |  |  |  |  |  |  |  |  |  |
| Alive | 21 | 91 | 14 | 13 | 51 | 63 | 0 | 0 | 12 | 80 | 19 | 95 |
| Dead | 2 | 9 | 34 | 31 | 11 | 14 | 0 | 0 | 3 | 20 | 1 | 5 |
| Unknown | 0 | 0 | 61 | 56 | 19 | 23 | 14 | 100 | 0 | 0 | 0 | 0 |

**Table 2.** Demographic and clinicopathologic characteristics of the Luxembourg cohort, Luxembourg Institute of Health.

|  | **Glioma (n=24)** |  | **Mesenchymal (n=14)** |  | **p-value** |
|  | **n** | **%** | **n** | **%** |  |
|---|---|---|---|---|---|
| **Sex** |  |  |  |  | 0.503 |
| Male | 16 | 66.67 | 7 | 50 |  |
| Female | 8 | 33.33 | 7 | 50 |  |
| Unknown | 0 | 0 | 0 | 0 |  |
| **Ethnicity** |  |  |  |  | 1 |
| Caucasian | 14 | 58.33 | 8 | 57.14 |  |
| African | 1 | 4.17 | 1 | 7.14 |  |
| Unknown | 9 | 37.5 | 5 | 35.71 |  |
| **Age at Diagnosis (yrs)** |  |  |  |  | 0.0151 |
| <45 | 17 | 70.83 | 5 | 35.71 |  |
| 45-59 | 7 | 29.17 | 4 | 28.57 |  |
| 60-75 | 0 | 0 | 4 | 28.57 |  |
| >75 | 0 | 0 | 1 | 7.14 |  |
| Unknown | 0 | 0 | 0 | 0 |  |
| **Time of Sample Collection** |  |  |  |  | 1 |
| Primary | 18 | 75 | 10 | 71.43 |  |
| Recurrence | 6 | 25 | 4 | 28.57 |  |
| Follow-Up | 0 | 0 | 0 | 0 |  |
| Unknown | 0 | 0 | 0 | 0 |  |
| **WHO Grade** |  |  |  |  | <0.001 |
| I | 0 | 0 | 6 | 42.86 |  |
| II | 23 | 95.83 | 1 | 7.14 |  |
| III | 1 | 4.17 | 2 | 14.29 |  |
| IV | 0 | 0 | 0 | 0 |  |
| Unknown | 0 | 0 | 5 | 35.71 |  |
| **Vital Status** |  |  |  |  | 1 |
| Alive | 10 | 41.67 | 5 | 35.71 |  |
| Dead | 4 | 16.67 | 2 | 14.29 |  |
| Unknown | 10 | 41.67 | 7 | 50 |  |

#### Independent Cohort for Cross-Platform Methylation Array Evaluation

An independent serum cohort from the NORLUX Neuro-Oncology Laboratory, Luxembourg Institute of Health (LIH; ethical approval by the National Committee for Ethics in Research [CNER], Luxembourg, protocol 201201/06), comprising gliomas (n = 24) and mesenchymal tumors (n = 14), was used for exploratory evaluation of cross-platform classifier performance and normalization strategies between Infinium MethylationEPIC v1 (EPIC v1) and v2 (EPIC v2) arrays.

#### Publicly Available Datasets

Publicly available datasets were incorporated according to their analytical purpose. For independent tissue validation, DNA methylation data generated on the Illumina HumanMethylation450 array from the National Center for Tumour Diseases (NCT), Heidelberg, and collaborating centers were used (GSE90496 [2], hosted by NCBI Gene Expression Omnibus [GEO] [22, 23]).

Development of the comprehensive classifier additionally incorporated publicly available datasets representing non-CNS tumors, inflammatory diseases, non-neoplastic neurological conditions, healthy controls, and less prevalent CNS tumor entities to construct the Control and “Other CNS Tumors” categories (GSE122126, GSE186381, GSE193208, GSE199173, GSE208758, GSE268584, and GSE311578) [24–30]. The control cohorts included healthy controls, non-neoplastic disease samples, including epilepsy, Alzheimer’s disease, high-altitude pulmonary edema, sepsis, and benign colorectal conditions, as well as non-CNS tumor samples including colorectal and bladder cancers (Supplementary Table 1).

#### Public Datasets for Deconvolution and Integrative Analyses

For cfDNA deconvolution, reference methylation profiles representing relevant cell and tissue types were assembled from publicly available datasets (GSE111428, GSE122126, GSE282216, GSE31848, GSE68379, and GSE85938) [24, 31–35]. These references were applied to the HBTC serum cohort, with publicly available control sera included as query samples and Heidelberg tumor tissue data (GSE90496) used for comparison between tissue- and liquid biopsy-derived signals.

For integrative methylation-gene association analyses using ELMER, matched DNA methylation and gene expression datasets were obtained from GEO and ArrayExpress (GSE242991, GSE242992 [36], GSE248471 and corresponding GLASS Synapse expression data [37], GSE183647 and GSE183653 [38–43], E-MTAB-7762, and E-MTAB-7768 [44]).

An overview of all publicly available cohorts used for classifier development, validation, deconvolution, and integrative analyses, including assay type, omics modality, accession number, and analytical purpose, is provided in Supplementary Table 1.

### 2. Blood Collection, cfDNA Extraction, and Methylation Profiling

#### Blood processing and cfDNA extraction

Peripheral blood was drawn for each patient at the time of surgery (newly diagnosed or recurrent specimens) and collected in two 10-mL K2 EDTA tubes for plasma preparation or two 8.5-mL serum separator tubes for serum preparation. Serum and/or plasma were processed within 2 h of collection whenever possible and separated by two-step centrifugation at 2,000 × g before being cryopreserved at −80 °C.

Processing and methylation profiling of serum and/or plasma samples were performed blinded to pathology and molecular subtypes. The cfDNA was extracted from serum and/or plasma using the Quick-cfDNA Serum & Plasma Kit from Zymo Research, and quantified using an Agilent Technologies 4200 TapeStation with cfDNA ScreenTape and reagents.

#### Methylation profiling and data generation

Serum/Plasma samples were profiled using Illumina Infinium HumanMethylation850 BeadChip (850k, EPIC v1) or EPIC v2 (930K) arrays according to the manufacturer’s instructions. A median cfDNA input of 32.1 ng per sample (IQR 20.01–75.20) was submitted for methylation profiling to the USC Norris Comprehensive Cancer Center, where raw DNA methylation data were generated.

#### Methylation Data Preprocessing and quality control

Raw IDAT intensities were extracted using the *minfi* package (v1.43.1) [45]. No profiled samples were excluded based on sample-level array QC. One meningioma sample was subsequently identified as a marked outlier relative to the remainder of the dataset, and excluded from all four principal HBTC classifier models described below. Following preprocessing, beta values were computed from the resulting `MethylSet` object with an `offset` of 100, as recommended by Illumina.

Probes mapping to sex chromosomes and those flagged in the hg38 EPIC manifest’s MASK_general field were excluded.

### 3. Classifier Development and Performance Evaluation

#### 3.1. Random forest modeling framework

Random forest (RF) was selected because of its suitability for high-dimensional omics data and its ability to capture complex, nonlinear relationships among predictors [46, 47]. RF combines predictions from multiple decision trees trained using randomized sample and feature selection, reducing model variance relative to individual decision trees. Given the relatively modest cohort size, feature selection was incorporated to identify informative CpG predictors and reduce dimensionality, while also mitigating the risk of overfitting.

RF classifiers were developed using two distinct approaches, termed the Heidelberg and HBTC Approaches. The primary classifier analyses in this study consist of four HBTC LB models spanning 4-, 5-, 6-, and 7-class configurations. The modified Heidelberg approach was evaluated as a reference benchmark to assess the performance of an established tissue methylation-classification strategy when adapted to liquid-biopsy data, where tumor-derived methylation signal is diluted by non-tumor cfDNA in the blood. The additional cross-platform, cross-specimen, and tissue-transfer analyses were exploratory.

##### Assessment of batch effects and batch correction

LB-derived DNA methylation data were preprocessed using the Illumina pipeline implemented in the *minfi* package to obtain beta values. Two alternative approaches, the use of raw intensities and NOOB background and dye-bias correction, were also evaluated, as described in the Supplementary Material. Principal component analysis (PCA) revealed potential batch effects associated with profiling date. To assess their impact, the modified Heidelberg Approach was initially evaluated both with and without cohort-level ComBat normalization (*sva* package v3.52.0) [48, 49]. Because batch correction did not materially affect classification performance in this assessment, ComBat was not retained in subsequent modified Heidelberg or HBTC classifier analyses. ComBat was applied only in the exploratory analyses combining EPIC v1 with EPIC v2 samples or serum with plasma samples, where platform or specimen type introduced an additional source of technical variation.

#### 3.2. Reference benchmark: modified Heidelberg approach (adapted from Capper et al.)

In this approach, we initially tested the classifier using the methodology described by Capper et al., 2018, to establish a performance benchmark. The classifier was evaluated using stratified 10-fold cross-validation, with feature selection and model training performed within each training fold and predictions generated exclusively for its held-out fold. Within each training fold, nine class-balanced bootstrap training sets were generated, each containing 16 samples per tumor class drawn with replacement. Feature selection was performed independently for each bootstrap training set. This approach involved RF-based feature selection across ∼743,000 methylation probes, partitioned into manageable subsets of 10,000 probes each. For each partition, 100 trees were grown using approximately 100 candidate probes per split (the default `mtry` for 10,000 predictors). RF-based probe ranking was repeated 100 times, and ranks were summed across iterations to identify the 10,000 highest-ranked probes for each model. Variable importance was assessed via the permutation-based measure, quantifying the decrease in classification accuracy when a probe’s values were shuffled, and summarized across all classes.

The top 10,000 most informative probes were used to train each of nine random forest models with 10,000 decision trees per model, using the corresponding class-balanced bootstrap training set. To enable calibrated, interpretable multiclass probabilities, Capper’s pipeline included a multinomial logistic regression with an L2 (ridge) penalty on the out-of-fold RF scores, using methylation class as the response [2]. Given our smaller sample size and the lower tumor DNA fraction typical of LB-derived data, we omitted the probability calibration step and its associated inner cross-validation loop. Instead, the predictions from the nine models were combined using two voting strategies. In the 7-of-9 agreement strategy, a sample was assigned to a tumor class only when at least seven models predicted the same class; otherwise, its prediction was designated “Undetermined.” The 7-of-9 threshold was selected to target a no-call rate of approximately 10–15%, balancing classification confidence against the proportion of samples receiving a definitive assignment. In the plurality strategy, a sample was assigned to the class receiving the largest number of votes, with ties designated “Undetermined.”

#### 3.3. HBTC approach: tumor-focused classifiers (4- and 6-class)

##### Model configurations

The baseline model was developed using the 4-class EPIC v1 serum cohort. To explore classifier performance across specimen types, array versions, and expanded class configurations, three additional configurations were evaluated: a) a model using EPIC v1 plasma samples, b) a model incorporating EPIC v2 serum samples, and c) a model expanding classification to six tumor classes by including haematopoietic and Schwann cell tumors.

##### Training and testing framework

Model performance was evaluated using repeated stratified 5-fold cross-validation. In each cross-validation repeat, the dataset was divided into five folds while maintaining class balance, with four folds (80%) used for training and the remaining fold (20%) held out for testing. Each fold served once as the test set within a complete 5-fold cross-validation cycle. Feature selection and model training were performed exclusively on the four training folds, and predictions were generated only for the corresponding held-out fold.

##### Differential methylation and feature selection

Tumor-specific CpG probes were identified using the Wilcoxon rank-sum test in a one-versus-all framework for each tumor class. P-values were adjusted for multiple testing using the false discovery rate (FDR). More than 1,000 CpG probes per tumor class were identified at an FDR < 0.1 threshold. Using the settings selected through the binary-model hyperparameter explorations described below, 50 CpG IDs per tumor class were retained, with their union forming the multiclass methylation signature. This has resulted in a 200-CpG signature for the 4-class model and a 300-CpG signature for the 6-class model. Random forest classifiers were trained using 500 trees. Model performance was evaluated using repeated 5-fold cross-validation over 100 iterations.

##### Hyperparameter tuning

Hyperparameter exploration was conducted using binary classification models for tumor classes with greater sample representation (>40 samples), rather than directly on the multiclass cohorts. These analyses examined how random forest performance, measured by Cohen’s κ, varied with training sample size, the number of trees, and the number of CpG predictors, providing insight into the learning behavior of random forests applied to methylation data. The number of predictors and trees each ranged from 100 to 10,000 in the grid analysis (Supplementary Figure 1A), while training-size analyses for glioma and meningioma evaluated the impact of varying the number of probes per tumor class (Supplementary Figures 1B and 1C). Additional details of these exploratory analyses are provided in the Supplementary Material.

#### 3.4. HBTC approach: comprehensive classifiers (5- and 7-class)

##### Model configurations

To better reflect clinical diagnostic workflows, we developed a comprehensive classification framework designed to evaluate broader classification across CNS and non-CNS conditions using LB methylation profiles. In contrast to our earlier tumor-focused models, this framework incorporated both tumor and non-tumor samples. The non-tumor and non-CNS tumor samples were grouped into a multi-cohort Control group, comprising non-CNS tumors, inflammatory diseases, non-neoplastic neurological conditions, and healthy controls, as detailed in Supplementary Table 1. Less prevalent CNS tumor types, including ependymal, haematopoietic, Schwann cell tumors, and “Other glioma” subtypes, were grouped into a heterogeneous “Other CNS Tumors” category. Using this expanded dataset, we developed comprehensive classification models comprising 5 and 7 diagnostic classes. The 7-class configuration further refined glioma classification by separating Glioblastoma, Glioma IDH-mutant, and Other Glioma into distinct classes. This approach enabled evaluation of classifier performance in a translationally relevant setting which includes both common tumor entities and diagnostically challenging or low-frequency groups.

##### Differential methylation and feature selection

Within each cross-validation training split, candidate CpG features were identified using FeatureSelect.V4 [50], a supervised differential-methylation procedure based on *limma* (v3.60.2) [50, 51], in which all pairwise contrasts among reference groups were fitted. CpGs were retained if they satisfied an effect-size threshold (|Δβ| ≥ 0.20), a multiple-testing criterion (FDR ≤ 0.01), and a maximum of 100 CpGs per contrast. The union of selected CpGs across contrasts formed the initial signature set. This signature set was subsequently refined within the same training split by fitting a random forest model (500 trees) and ranking CpGs by Mean Decrease in Gini importance, after which the top-ranked features were used for model training and evaluated on the corresponding held-out data.

##### Model training and cross-validation

Model performance was assessed using stratified 5-fold cross-validation, with folds constructed to preserve class representation. Within each fold, after feature selection and importance ranking, we trained a series of random forest classifiers using the top 200 probes, each fit with 500 trees, and generated predictions for the held-out fold. Performance metrics were computed by pooling out-of-fold predictions across all folds to obtain an overall confusion matrix, from which accuracy and Cohen’s κ were derived.

#### 4. Independent Tissue Validation of LB-Derived Signatures

Tumor-specific differentially methylated probes (DMPs) were initially identified in the LB 4-class cohort using the HBTC Approach described in Section 3.3, generating a 200-CpG methylation signature optimized for distinguishing tumor classes in serum samples. To evaluate the generalizability of this LB-derived signature, we assessed its performance in an independent tumor tissue cohort from Heidelberg, which differed both in specimen source (tumor tissue vs. LB) and methylation platform (Illumina HumanMethylation450 vs. EPIC v1).

Following cross-platform harmonization, the 200-CpG 4-class LB signature and the 6-class LB-derived signature, of which 294 CpGs were retained in the Heidelberg cohort, were evaluated in the independent tissue samples by training a separate classifier for each signature (Figures 2A and 2B). The overall validation strategy is outlined in Figure 2C.

To enable direct comparison across platforms, DNA methylation data from the Heidelberg cohort were harmonized to the EPIC v1 platform using the `mLiftOver` [52] function from the *sesame* package (v1.22.1) [53]. This procedure adjusted beta values to account for platform differences, including missing probes and probe design discrepancies.

#### 5. Exploratory Cross-Platform and Cross-Specimen Evaluation

Exploratory analyses were performed to evaluate classifier performance across array platforms and specimen types. The original 4-class HBTC EPIC v1 serum cohort was supplemented with plasma-derived EPIC v1 samples (meningioma, n = 10; pituitary tumor, n = 24) and serum-derived EPIC v2 samples (glioma, n = 24; mesenchymal tumors, n = 14). These datasets enabled evaluation of cross-platform normalization strategies and the performance of a multiplatform classification framework. Because the added EPIC v2 and plasma subsets were too small to support fold-specific batch adjustment, ComBat parameters for these exploratory analyses were estimated using the full combined cohorts. Accordingly, these analyses involved retraining the models on the combined cohorts rather than applying a fixed model to the added samples, and therefore do not establish interchangeability between serum and plasma or between EPIC v1 and EPIC v2.

#### 6. Exploratory Assessment of Biological Relevance

Pathway analysis, ELMER, and methylation-based deconvolution were performed as complementary exploratory analyses to assess whether the methylation patterns underlying the classifiers reflected biologically meaningful CNS tumor-associated signals rather than dataset-specific discriminatory patterns. These analyses were not intended to characterize the molecular biology of the individual tumor types, which would require appropriately powered tissue-based cohorts. Instead, each analysis examined a different aspect of biological plausibility: pathway analysis assessed whether the tumor class-associated methylation patterns from which the classifier signatures were derived were preferentially linked to established cancer- and CNS-related biological processes; ELMER evaluated whether classifier-signature CpGs showed plausible methylation-expression relationships in independent tumor tissue datasets; and methylation-based deconvolution assessed whether serum methylation profiles contained relative contributions consistent with CNS tumor-associated methylation signals.

##### Pathway enrichment analysis of tumor class-specific differential methylation

To assess the biological relevance of the tumor class-specific methylation patterns and identify pathways associated with tumor-associated DNA methylation alterations, we performed differential methylation analysis using the HBTC Approach, as mentioned earlier. Differential methylation analyses were performed separately for each tumor class using one-tumor-class-versus-rest comparisons. All eligible CpGs assigned to promoter or enhancer regions were retained for gene-level ranking, and the resulting complete ranked gene lists were used as input for GSEA, rather than restricting the analysis to the final classifier signature. However, the genes associated with the LB signature CpGs were concentrated at the extremes of the ranked lists because these probes represented the strongest tumor class-specific differential methylation signals. CpG-to-gene mappings were generated for CpG sites overlapping GENCODE gene loci, using GENCODE v45 for gene and promoter coordinates [54, 55]. Enhancer and regulatory interaction annotations were derived from GeneHancer v5.18, as distributed through version 5.26 of the UCSC GeneHancer track [56, 57] promoter and enhancer annotations. Only CpGs assigned to promoter or enhancer regions were retained for downstream analysis, whereas CpGs mapped solely to gene bodies were excluded.

For each gene, CpG-level statistical significance was summarized by selecting the regulatory probe with the minimum p-value among its associated probes. Gene-level scores were then calculated as the sign of the mean methylation difference multiplied by the negative base-10 logarithm of the p-value for the selected probe, such that positive scores indicated relative hypermethylation and negative scores indicated relative hypomethylation in the tumor class of interest. These ranked gene lists were used as input for gene set enrichment analysis using the *fgsea* (Fast Gene Set Enrichment Analysis) algorithm (v1.30.0) [58, 59], with separate enrichment runs performed for each tumor class.

Gene set collections from the Molecular Signatures Database (MSigDB, release v2025.1.Hs) [58, 60], including KEGG [61, 62] (C2) and Gene Ontology [63, 64] (C5), were used to identify pathways and Gene Ontology terms enriched among genes linked to LB-derived hypermethylated and hypomethylated probes.

##### Integrative methylation-expression analysis using ELMER

To evaluate whether signature CpGs were associated with putative gene regulatory relationships, we applied the *ELMER* framework [65, 66], which integrates DNA methylation and gene expression data. Publicly available datasets containing matched methylation and transcriptome profiles were assembled from GSE242991, GSE242992, GSE248471, GSE183647, GSE183653, E-MTAB-7762, and E-MTAB-7768, comprising ependymal (n = 71), glioma (n = 58), meningioma (n = 185), and pituitary tumor (n = 86) samples. Because each public dataset was tumor-type-specific, study source and tumor class were fully confounded at the dataset level. Cross-study batch correction was therefore not applied to the *ELMER* input to avoid removing tumor-class-associated biological variation together with technical variation. Accordingly, *ELMER* was used as an exploratory, hypothesis-driven analysis to assess whether CpGs in the predefined 200-CpG classifier signature participated in plausible methylation-expression relationships rather than for genome-wide regulatory discovery. To increase sensitivity for identifying candidate regulatory relationships within this restricted probe set, differentially methylated probes were selected using an adjusted p-value cutoff of 0.1 and a minimum methylation difference of 0.01, and probe-gene pairs were retained using an empirical p-value cutoff of 0.1. Pearson correlation p-values were calculated separately for descriptive reporting and were not used as *ELMER* significance criteria.

*ELMER* analysis was performed in supervised mode, with each tumor type designated as the foreground group and remaining tumor classes pooled as background. Differentially methylated probes were identified using `get.diff.meth` under the aforementioned adjusted p-value threshold. Two complementary regulatory-region analyses were then performed. In the distal analysis, promoter-distal CpGs were linked to as many as 10 neighboring genes using `GetNearGenes`. In the promoter analysis, CpGs located within ±2 kb of a transcription start site were mapped directly to the promoter gene or genes they overlapped, rather than to surrounding flanking genes. Probe-gene associations were evaluated separately for the distal and promoter analyses using `get.pair` with 1,000 permutations. ELMER-retained probe-gene pairs were then intersected with the class-specific 50-CpG classifier signatures, and pairs involving these signature CpGs were combined across the promoter and distal analyses. For each retained signature-associated pair, Pearson correlation coefficients were calculated separately within the tumor class, within the pooled background group, and across all samples combined. For the all-sample correlations, a Bonferroni threshold of 0.05/213 (p < 2.35 × 10⁻⁴) was applied across the 213 signature-associated probe-gene correlations evaluated in the combined distal and promoter analyses. Representative inverse methylation-expression associations were selected for visualization and interpretation.

To determine whether genes identified in the *ELMER* probe-gene pairs had previously been reported as differentially expressed in CNS tumors, results from the distal and promoter ±2-kb analyses were combined to a set of Ensembl gene identifiers. Approved gene symbols, and aliases were retrieved from the Open Targets Platform [67], and the analysis was restricted to protein-coding genes. Direct target-disease associations were then retrieved from Open Targets for CNS neoplasm, glioma, ependymoma, meningioma, and pituitary gland neoplasm. Protein-coding genes with a positive association score and evidence from the Expression Atlas [68] data source were considered to have CNS tumor-related differential-expression support. Enrichment was assessed using a hypergeometric test comparing the proportion of Expression Atlas-supported genes in the combined *ELMER* gene set with the corresponding proportion among 20,097 human protein-coding genes.

##### Methylation-based Deconvolution

To estimate the relative contribution of tumor and non-tumor derived cfDNA fragments in circulation, we applied the *methylCIBERSORT* framework (v0.2.1) [50] in conjunction with *CIBERSORTx* [69, 70]. This approach uses methylation signatures derived from purified reference cell populations to infer the relative contribution of each cell type within a mixed sample. Because serum does not contain intact cells, the method was applied to cell-free DNA (cfDNA), and the estimated “cell fractions” represent reference-dependent relative contributions of cfDNA fragments originating from different tissues [50].

We applied this approach to 450K and EPIC-v1 data from CNS liquid biopsy samples and class-matched tumor tissues to infer the composition of cfDNA and compare patients with CNS tumors to non-tumor controls. Harmonization to the 450K probe set was required to ensure compatibility with the *methylCIBERSORT* reference matrix, which is based on the Illumina HumanMethylation450 platform.

To build an approximate reference for CNS liquid biopsies, we first created two composite categories, “ImmuneCells” and “StromalCells”, from the immune and stromal reference profiles provided by *methylCIBERSORT* (`StromalMatrix_V2`). We then generated a “CNSTumorCells” reference by aggregating publicly available tumor cell lines (e.g. glioma, glioblastoma and ependymal tumors), and an “OtherNormalCells” reference from epithelial cell lines representing organs known to contribute to circulating cfDNA (Supplementary Table 1). Publicly available methylation dataset from serum of healthy individuals (GSE208758) served as liquid-biopsy controls, and the HBTC serum cohort represented the primary query dataset. Because cohort source and biological group were partially confounded, this exploratory comparison was performed without cross-cohort batch correction to avoid removing true tumor class methylation differences together with the technical variation. To contextualize the tumor-derived cfDNA signal, the same deconvolution framework was applied to class-matched bulk tumor tissues from the Heidelberg cohort (ependymal and glioma), enabling direct comparison of serum-derived and tissue-derived tumor signals (GSE90496).

We applied the standard *methylCIBERSORT* feature-selection procedure (`FeatureSelect.V4`; Δβ = 0.2, FDR = 0.01) to define a set of informative CpGs and construct signature and mixture matrices. These were submitted to *CIBERSORTx* to obtain normalized fraction estimates for ImmuneCells, StromalCells, CNSTumorCells and OtherNormalCells in each serum and tumor sample.

#### 7. Statistical Analysis

All data processing and statistical analyses were performed in R (v4.4.1). Group differences in categorical demographic and clinical variables were evaluated using χ² tests. PCA was used to assess batch effects, which were corrected with `ComBat` when appropriate. For the HBTC approach, tumor-specific CpG probes were identified by one-versus-all Wilcoxon rank-sum tests with false discovery rate (FDR) adjustment and used to train random forest classifiers. Model performance was evaluated using stratified 5-fold cross-validation repeated over 100 iterations, depending on the classifier framework, and summarized by accuracy and Cohen’s kappa (κ) with corresponding IQR ranges. For methylation-based deconvolution, informative CpGs were selected using the standard *methylCIBERSORT* procedure (Δβ = 0.2, FDR = 0.01), and normalized fraction estimates were obtained with *CIBERSORTx*.

## Results

### 1. Demographic and Clinical Characteristics of the Study Cohorts

In the HBTC cohort, race/ethnicity and sex did not differ significantly across tumor classes (χ² tests: p=0.37 and p=0.16, respectively). In contrast, age at diagnosis differed across classes (p=0.008), with patients younger than 45 years concentrated in the ependymal (52%) and Schwann cell (50%) groups, whereas patients aged 60–75 years predominated in the haematopoietic group (60%). These age differences are consistent with established variation in age at diagnosis across CNS tumor types [71]. Time of sample collection also differed (p<0.001), primarily because recurrent disease samples were most frequent among gliomas (50%), while primary-diagnosis samples predominated in the other classes. Differences in WHO grade and vital status at last follow-up (both p<0.001) largely reflected the concentration of grade IV tumors and documented deaths in the glioma group, compared with predominantly lower-grade tumors and higher proportions of patients recorded as alive in the other classes [1]. In the independent LIH serum cohort, age at diagnosis and WHO grade differed between the two tumor groups (p=0.015 and p<0.001, respectively), whereas sex, ethnicity, time of sample collection, and vital status at last follow-up did not differ significantly. Demographic and clinical characteristics are summarized in Tables 1 and 2.

### 2. Model Accuracy is Influenced by Data Preprocessing, Class Diversity and Approach

In the 4-class modified Heidelberg reference benchmark, the 7-of-9 voting strategy classified 194 samples and designated 34 (14.9%) as undetermined. Among the classified samples, accuracy was 0.876 (95% CI: 0.822–0.919) and Cohen’s κ was 0.801. The plurality voting strategy assigned a class to all samples, achieving an accuracy of 0.816 (95% CI: 0.759–0.864) and κ of 0.710. Thus, the 7-of-9 strategy achieved higher accuracy among classified samples at the cost of a lower classification coverage of 85.1%, whereas plurality voting classified all samples.

In contrast, the HBTC Approach achieved higher accuracy than the modified Heidelberg benchmark for the same four tumor classes, while providing complete classification coverage. Across 100 repeats of stratified 5-fold cross-validation (CV), the 4-class HBTC model achieved a median accuracy of 0.903 (IQR: 0.899–0.907) and a median κ of 0.844 (IQR: 0.836–0.851). In the 6-class cohort, performance declined, reflecting increased class complexity. Across 100 repeats of 5-fold CV, median accuracy was 0.767 (IQR: 0.760–0.775) and median κ was 0.667 (IQR: 0.657–0.679) (Table 3).

**Table 3.** Performance of HBTC and comprehensive random forest classifiers summarized across 100 repeats of stratified 5-fold cross-validation.

| **Model / Cohort** | **Validation scheme** | **Aggregation** | **Accuracy** | **Accuracy interval / spread** | **Kappa (κ)** | **Kappa interval / spread** |
|---|---|---|---|---|---|---|
| **HBTC 4-class** | 100 repeats of stratified 5-fold cross-validation | Median | 0.903 | IQR: 0.899–0.907 | 0.844 | IQR: 0.836–0.851 |
| **HBTC 6-class** | 100 repeats of stratified 5-fold cross-validation | Median | 0.767 | IQR: 0.760–0.775 | 0.667 | IQR: 0.657–0.679 |
| **Comprehensive 5-class** | 100 repeats of stratified 5-fold cross-validation | Median | 0.907 | IQR: 0.905–0.911 | 0.859 | IQR: 0.856–0.865 |
| **Comprehensive 7-class** | 100 repeats of stratified 5-fold cross-validation | Median | 0.861 | IQR: 0.858–0.865 | 0.795 | IQR: 0.789–0.800 |

The 4-class HBTC model achieved sensitivities of 0.96 for ependymal tumors, 0.94 for gliomas, 0.85 for meningiomas, and 0.86 for pituitary tumors. Specificity ranged from 0.88 for gliomas to 1.00 for ependymal and pituitary tumors, with a value of 0.95 for meningiomas (Figure 1A). In the 6-class model, sensitivity remained high at 0.94 for gliomas, 0.93 for pituitary tumors, and 0.85 for meningiomas, but decreased to 0.57 for ependymal tumors. Sensitivities for the additional Schwann cell and haematopoietic tumor classes were 0.25 and 0.00, respectively. Specificity ranged from 0.90 to 1.00 across the six classes (Figure 1B).

**Figure 1.**
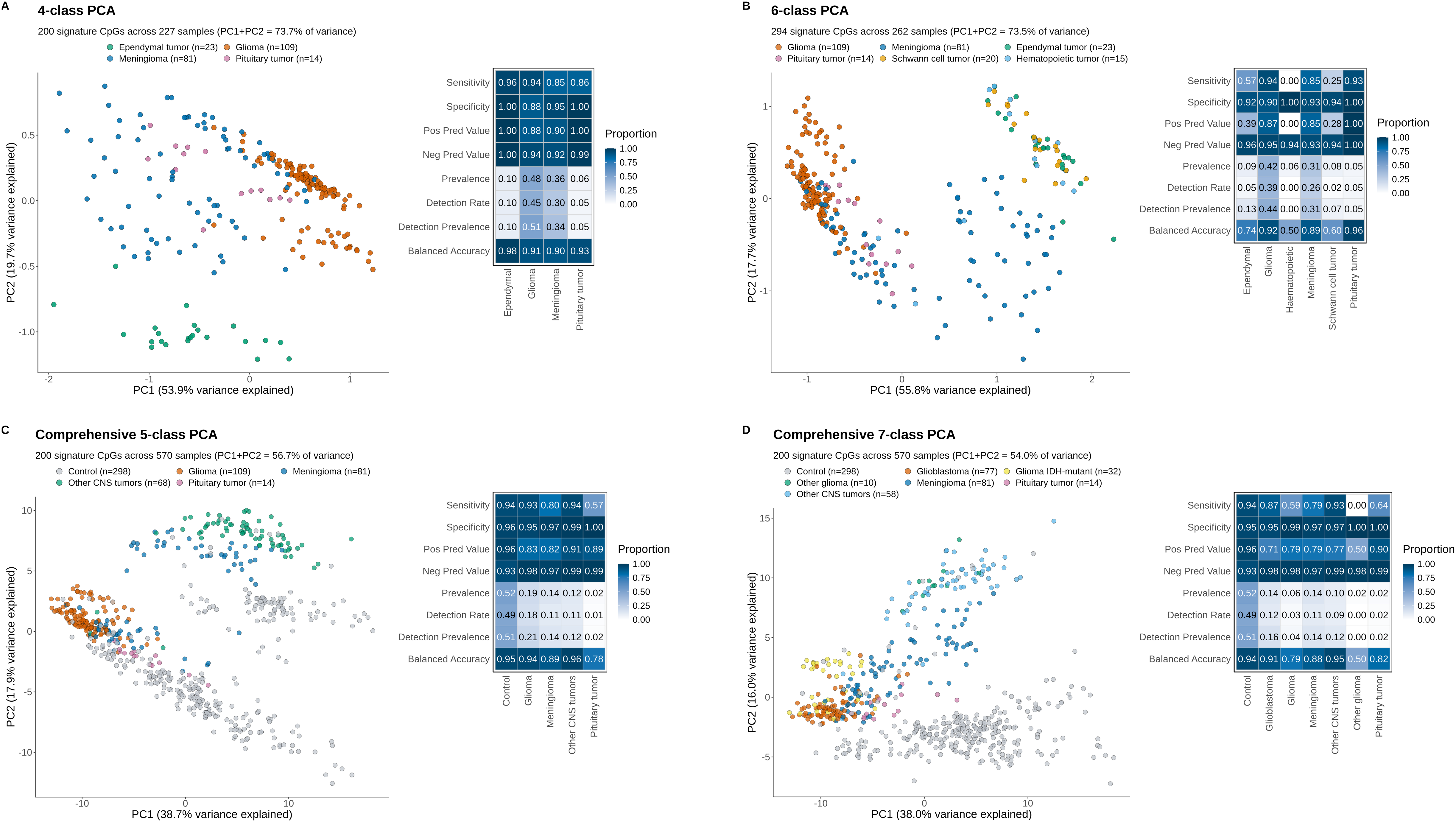
Serum-derived DNA methylation-based classification models of CNS tumors. Principal component analysis (PCA) and classification performance are shown for the 4-class (A), 6-class (B), comprehensive 5-class (C), and comprehensive 7-class (D) models. PCA panels visualize the sample distribution using the methylation signature selected in repeat 1, fold 1; in contrast, values in the adjacent heatmaps represent the median of each performance metric across 100 repeats of stratified 5-fold cross-validation. The heatmaps show class-specific performance metrics obtained with `caret::confusionMatrix`, including sensitivity, specificity, positive predictive value, and balanced accuracy.

### 3. Comprehensive Classifiers Maintain High Overall Accuracy Across Expanded Diagnostic Categories

The 5-class comprehensive classifier achieved overall performance comparable to that of the 4-class tumor-focused HBTC model, despite the inclusion of controls and the aggregation of less prevalent CNS tumor entities. Across 100 repeats of stratified 5-fold cross-validation, using pooled out-of-fold predictions within each repeat, the 5-class model achieved a median accuracy of 0.907 (IQR: 0.905–0.911) and a median κ of 0.859 (IQR: 0.856–0.865). Further refinement of glioma classification in the 7-class model yielded a median accuracy of 0.861 (IQR: 0.858–0.865) and a median κ of 0.795 (IQR: 0.789–0.800). Both comprehensive models exhibited limited variability in overall performance across cross-validation repeats (Table 3).

The 5-class comprehensive model achieved sensitivities of 0.94 for both controls and Other CNS Tumors and 0.93 for gliomas, with lower sensitivities for meningiomas (0.80) and pituitary tumors (0.57). Specificity ranged from 0.95 to 1.00 across all five classes (Figure 1C). In the 7-class model, sensitivities were highest for controls (0.94) and Other CNS Tumors (0.93), followed by glioblastomas (0.87) and meningiomas (0.79). Lower sensitivities were observed for pituitary tumors (0.64), IDH-mutant gliomas (0.59), and Other Glioma (0.00). Specificity remained between 0.95 and 1.00 across all seven classes (Figure 1D). Collectively, both comprehensive classifiers maintained high overall accuracy and class-specific specificity, although sensitivity varied considerably across diagnostic categories.

### 4. LB-Derived Methylation Signatures Retain Discriminatory Capacity in Independent Tumor Tissue

PCA of the independent Heidelberg tissue cohort using the 200-CpG LB-derived methylation signature revealed pronounced separation across the four tumor classes (Figure 2A). The tissue-based classifier trained using this signature achieved an accuracy of 0.966 (95% CI: 0.930–0.986) and a κ of 0.949 in the held-out test set. The corresponding 6-class tissue-based classifier achieved an accuracy of 0.963 (95% CI: 0.929–0.984) and a κ of 0.949 (Figure 2B). These findings demonstrate that the discriminatory methylation features identified in serum retain their classification utility in independent tumor tissue.

**Figure 2.**
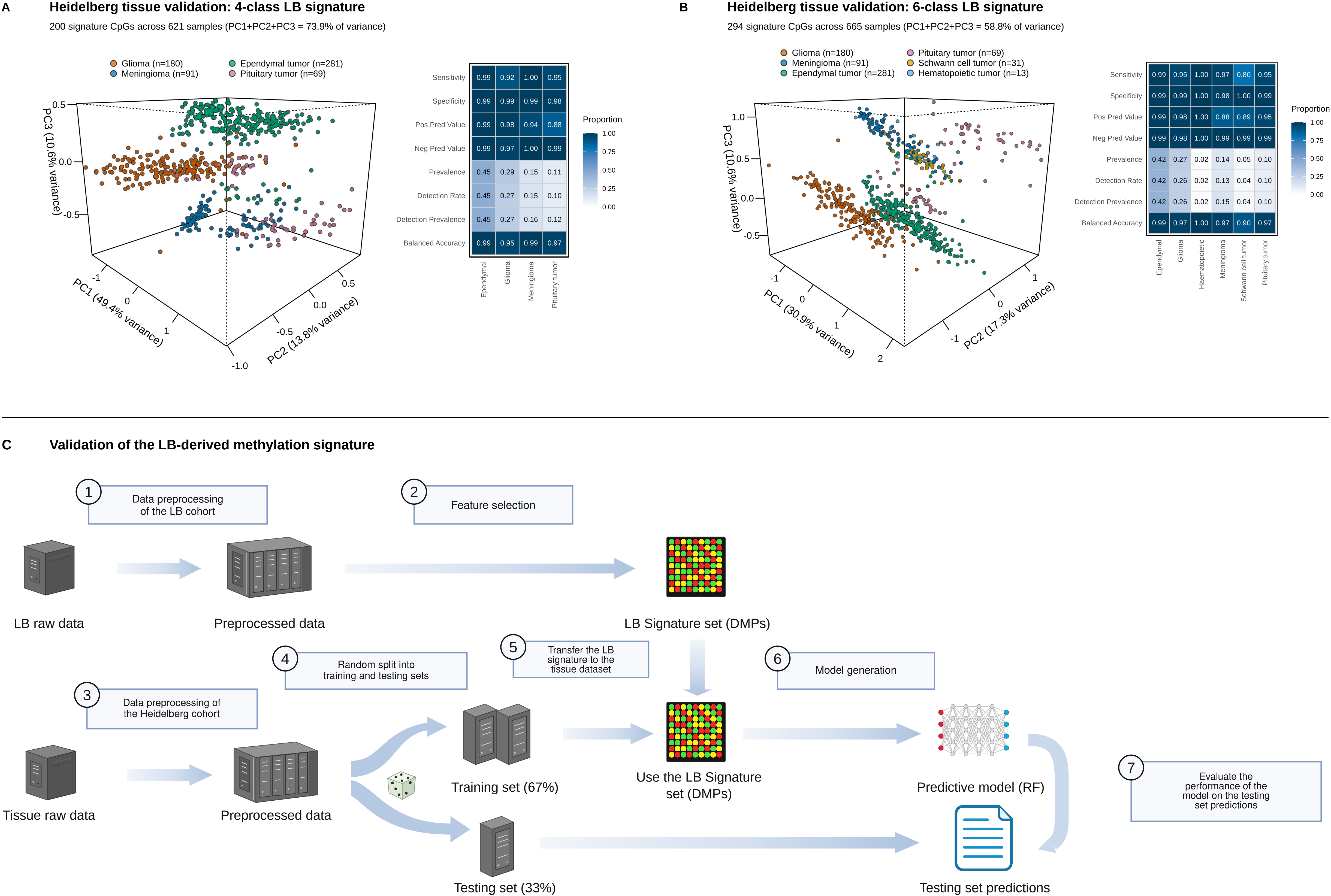
Validation of liquid biopsy-derived methylation signatures in an independent tumor tissue cohort. (A) PCA of the Heidelberg tumor tissue cohort using the 200-CpG liquid biopsy (LB) methylation signature derived from the 4-class model. The adjacent heatmap summarizes class-specific classification performance metrics, including sensitivity, specificity, and balanced accuracy. (B) Corresponding analysis using the 6-class LB-derived signature; 294 signature CpGs were retained for analysis in the Heidelberg cohort. The adjacent heatmap shows the corresponding class-specific classification performance. (C) Schematic of the validation strategy: differentially methylated probes (DMPs) identified in the liquid biopsy (LB) cohort were used to construct a methylation signature, which was then applied to train a random forest model for the classification of tumor samples in an independent tissue cohort (Heidelberg). This approach assesses the generalizability of the LB-derived methylation signatures across independent cohorts, sample types, and methylation-array platforms.

### 5. Exploratory Classifier Performance Across Specimen and Platform Types

To explore classifier performance across specimen types, plasma samples profiled using EPIC v1 were incorporated into the original 4-class serum cohort. The resulting HBTC model achieved a median accuracy of 0.881 (IQR: 0.874–0.885) and a median κ of 0.822 (IQR: 0.811–0.828). Incorporation of EPIC v2 serum samples yielded a median accuracy of 0.875 (IQR: 0.872–0.883) and a median κ of 0.793 (IQR: 0.786–0.806). Overall classification accuracy remained above 87% in both exploratory configurations.

### 6. Tumor Class-Specific Methylation Patterns Are Associated With Cancer- and CNS-Related Pathways

Tumor class-specific differential methylation revealed distinct patterns of hypermethylation and hypomethylation across promoter and enhancer regions, as detailed in the Supplementary Material and Supplementary Figure 2. Across the tumor-class contrasts, gene set enrichment analysis of these methylation patterns identified KEGG pathways related to cancer signaling, immune responses, and CNS biology, including MAPK, WNT, and VEGF signaling, as well as pathways associated with cell adhesion, migration, angiogenesis, chemokine signaling, T-cell receptor signaling, and axon guidance (Supplementary Figure 3). The complete pathway enrichment results are presented in Supplementary Figures 3–10.

Directional enrichment analysis of the signed gene rankings revealed tumor class-specific methylation patterns, with several pathways exhibiting enrichment in opposite directions across tumor classes. For example, focal adhesion, regulation of actin cytoskeleton, neurotrophin signaling, and pathways in cancer were enriched among genes linked to hypermethylated CpGs in glioma but hypomethylated CpGs in meningioma. Additionally, chemokine signaling was associated with hypermethylated CpGs in glioma, whereas MAPK signaling was associated with hypomethylated CpGs in meningioma (Supplementary Figure 3).

Gene Ontology analysis further demonstrated enrichment of gene sets related to CNS structure and function among genes linked to LB-derived hypermethylated and hypomethylated probes, including synapses, postsynaptic structures and synaptic membranes, neuron projections, axons, somatodendritic compartments, dendritic trees, and cell junctions. Collectively, these findings link the methylation patterns underlying the LB-derived signatures to cellular components relevant to CNS tumor cellular organization, cytoskeletal organization, cell adhesion, and the tumor microenvironment (Supplementary Figure 5). We additionally performed pathway analyses using differentially methylated probes identified in tumor-vs.-healthy-control comparisons. These analyses yielded similar enrichment patterns across KEGG and GO Biological Process, Cellular Component, and Molecular Function gene sets (Supplementary Figures 7–10).

### 7. LB-Derived Signature CpGs Exhibit Biologically Relevant Methylation-Expression Associations

Combining the results of the distal and promoter analyses performed with ELMER identified ELMER-retained probe-gene pairs across the four tumor types. Among these pairs, inverse relationships between DNA methylation and gene expression were observed, consistent with putative regulatory relationships inferred by ELMER. Representative examples include *NENF* (cg17979628, r = −0.364, p = 5.66e-14), *CCNE2* (cg06513244, r = −0.352, p = 3.88e-13), *EPHB1* (cg10351795, r = −0.561, p = 1.53e-34), and *CCT6A* (cg06112082, r = −0.461, p = 2.03e-22), each showing an inverse methylation-expression relationship when all samples were analyzed together (Figure 3). Because these correlations combine the tumor and background groups, they may partly reflect between-group differences. The Pearson p-values shown are unadjusted; however, all four also met the Bonferroni threshold applied across the 213 all-sample Pearson correlations for signature-associated probe-gene pairs from the combined distal and promoter analyses (Bonferroni threshold, p < 2.35 × 10⁻⁴). In addition, these representative genes have also been implicated in CNS tumor-relevant biology in prior studies, including altered circulating neudesin concentrations in patients with primary brain tumors for *NENF* [72], downregulation of CCNE2 by Regnase-2 accompanied by inhibition of glioblastoma cell proliferation [73], ligand-dependent suppression of glioma invasion by *EPHB1*, whose expression was associated with favorable survival [74], and increased expression and amplification of *CCT6A* in glioblastoma, together with an association with poorer survival [75].

**Figure 3.**
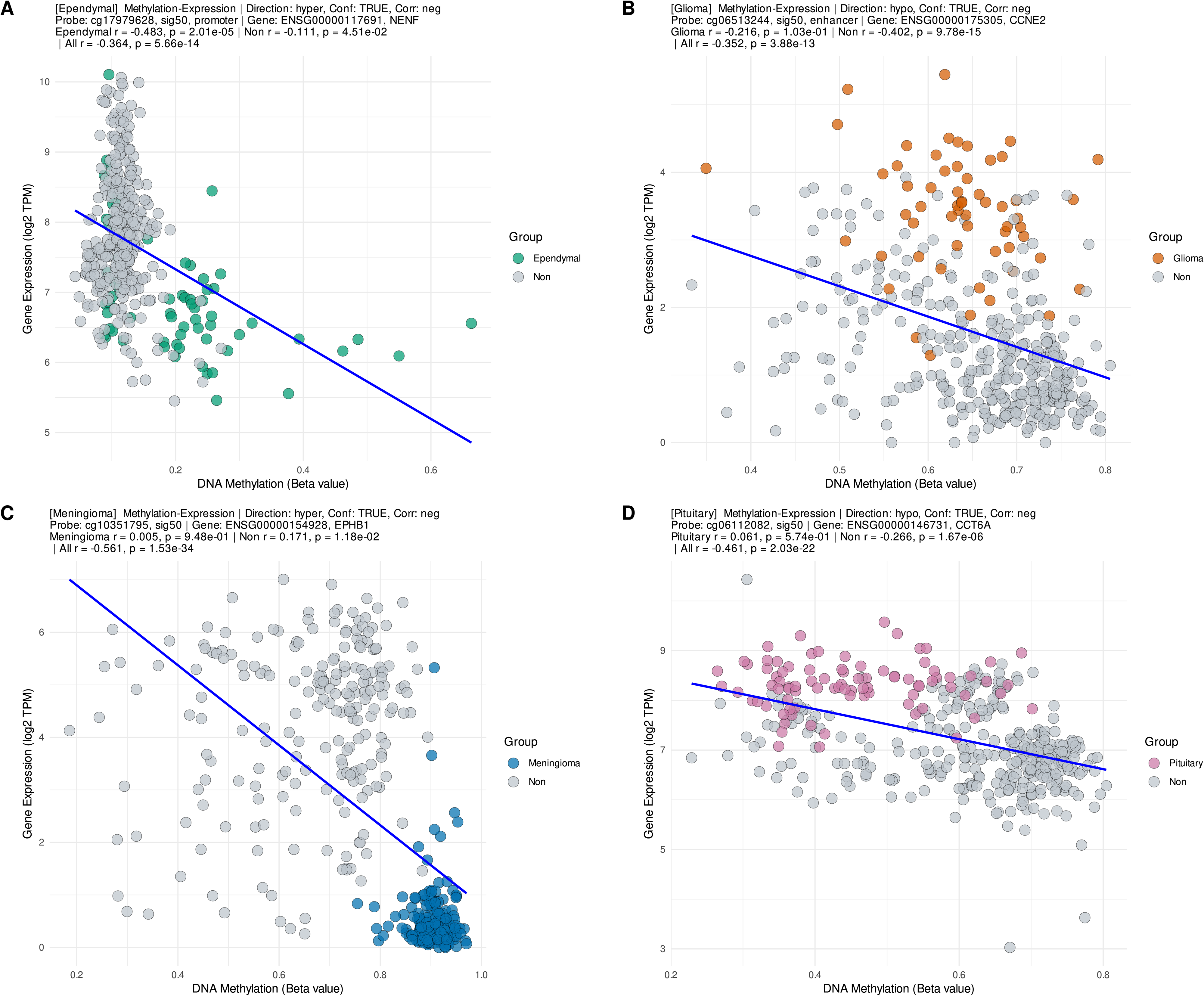
ELMER methylation-expression scatterplots showing one representative signature probe-gene pair for each of the four tumor types, illustrating inverse methylation-expression relationships across all samples: (A) Ependymal, cg17979628-*NENF* (r = −0.364, p = 5.66e-14); (B) Glioma, cg06513244-*CCNE2* (r = −0.352, p = 3.88e-13); (C) Meningioma, cg10351795-*EPHB1* (r = −0.561, p = 1.53e-34); and (D) Pituitary, cg06112082-*CCT6A* (r = −0.461, p = 2.03e-22). Points denote individual samples (beta value on the x-axis, log_2_ TPM on the y-axis); fitted lines and Pearson r summarize the negative association.

Open Targets analysis identified direct Expression Atlas evidence of CNS tumor-associated differential expression for 34 of the 204 protein-coding genes represented in the combined distal and promoter *ELMER* probe-gene pairs, compared with 2,104 of 20,097 protein-coding genes in the background set. This overrepresentation was statistically significant (upper-tail hypergeometric p = 0.0043), indicating that genes linked to the LB-derived methylation signature through *ELMER* were more likely than expected by chance to have previously reported differential expression in CNS tumors. Together, these findings support the biological relevance of the inferred CpG-gene associations and indicate that genes previously reported as differentially expressed in CNS tumors are overrepresented among those linked to the LB-derived methylation signature through ELMER.

### 8. Serum Methylation Deconvolution Reveals Differences in Inferred cfDNA Contributions Between CNS Tumor Patients and Controls

Methylation-based deconvolution revealed differences in the inferred relative cfDNA contributions between patients with CNS tumors and healthy controls. Serum samples from patients with CNS tumors exhibited contributions attributed to the CNSTumorCells and OtherNormalCells reference categories, accompanied by a significantly lower relative immune-derived fraction compared with controls (Wilcoxon test p-values for tumor-versus-control comparisons are shown for all four reference categories; Figure 4A). Application of the same deconvolution framework to independent tumor tissue methylation profiles revealed predominant contributions from the CNSTumorCells and OtherNormalCells reference categories, with variable but generally lower immune and stromal contributions (Figure 4B). Across diagnostic groups, control sera exhibited predominantly immune-associated methylation signals, whereas sera from patients with CNS tumors showed greater inferred contributions from CNS tumor-associated and other non-immune reference categories (Figure 4C).

**Figure 4.**
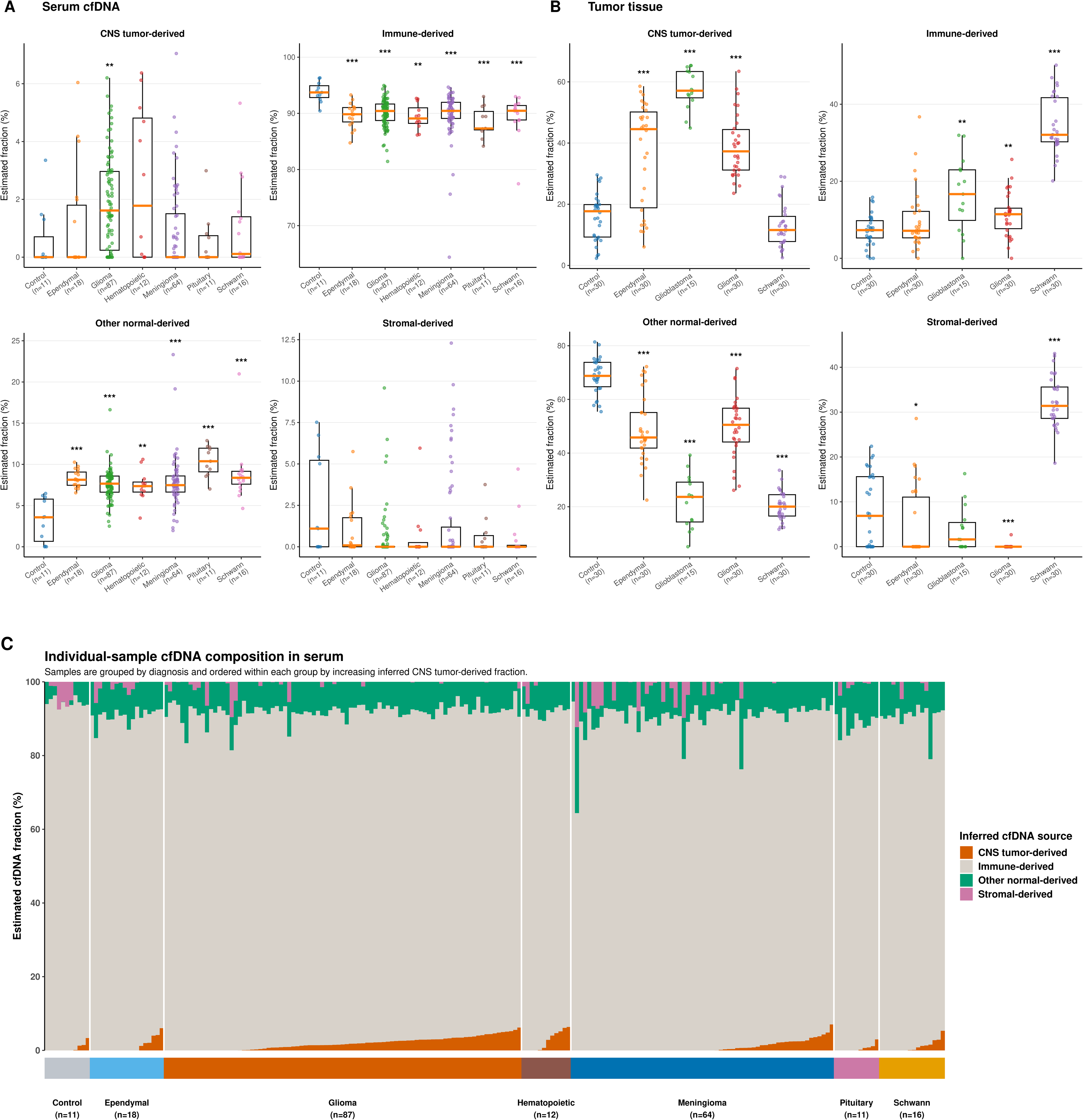
DNA methylation-based deconvolution of liquid biopsy and tumor tissue samples. Boxplots show *CIBERSORTx*-derived relative fractions of CNSTumorCells, ImmuneCells, OtherNormalCells, and StromalCells across groups, with Wilcoxon rank-sum test p-values indicated. (A) Estimated cfDNA cell-type fractions in serum from healthy controls and CNS tumor patients. (B) Corresponding deconvolution of CNS tumor tissue methylation profiles, illustrating the predominance of tumor-derived and other non-haematopoietic DNA within tumor samples. (C) Stacked barplots of the same *CIBERSORTx*-derived fractions in serum cfDNA, shown at the individual-sample level (y-axis, percent). Each bar represents one serum sample. The color strip below indicates the diagnostic group (Control, Ependymal, Glioma, Haematopoietic, Meningioma, Pituitary and Schwann cell tumors).

## Discussion

In this study, we demonstrate that DNA methylation profiling of serum-derived cfDNA supports multiclass classification of CNS tumors, with overall classification accuracies of approximately 90% in both tumor-focused 4-class and comprehensive 5-class models. The discriminatory methylation signatures identified in serum retained their classification utility in an independent tumor tissue cohort, supporting the preservation of tumor-associated methylation information across specimen types. These findings build upon the principles established by tissue-based DNA methylation classifiers, which have substantially improved diagnostic precision and reproducibility in CNS tumor pathology [2, 5, 7, 76], and demonstrate that discriminatory tumor-associated methylation information can be recovered despite the dilution and biological complexity of the circulating cfDNA pool.

Most previous CNS liquid biopsy methylation studies, including plasma-based cfMeDIP-seq analyses and array-based profiling of serum or plasma cfDNA, have focused primarily on binary or one-versus-rest classification frameworks designed to address specific diagnostic questions, such as distinguishing gliomas from healthy controls or other tumor types [11, 18–20]. These studies established the feasibility of methylation-based liquid biopsy for individual CNS tumor entities. More recently, Smith et al. developed M-PACT, a deep neural network that achieved highly accurate multiclass classification of pediatric CNS tumors using cerebrospinal fluid (CSF) cfDNA methylomes while also enabling tumor fraction estimation and copy-number analysis [77]. Complementing these advances, the present study demonstrates that array-based DNA methylation profiling of serum-derived cfDNA can support multiclass molecular classification within a unified framework using a readily accessible blood-derived specimen.

Expanding diagnostic coverage introduces additional biological and statistical challenges, including class imbalance, intra-class heterogeneity, and variability in tumor-derived cfDNA abundance. The decline in classification performance observed when the tumor-focused framework was expanded from four to six classes illustrates these challenges. However, training-size analyses demonstrated that performance improved with increasing sample size (Supplementary Figures 1B and 1C), suggesting that at least part of the current limitation may reflect cohort composition rather than intrinsic constraints of methylation-based liquid biopsy. These findings highlight the importance of having a sufficient number of samples representing each tumor class when expanding diagnostic coverage, rather than simply increasing the number of categories included in the model.

Notably, the comprehensive 5-class model maintained overall classification performance comparable to that of the 4-class tumor-focused model despite the inclusion of non-CNS tumors and non-tumor controls and the aggregation of less prevalent CNS tumor entities (Figures 1A and 1C). These findings suggest that the organization of diagnostic categories, in addition to their number, is an important consideration in multiclass classifier development. The comprehensive classification framework may provide a foundation for a triage-oriented approach in which common tumor entities are classified individually, while less prevalent or heterogeneous entities are assigned to broader diagnostic categories. Complementary confidence-aware strategies, such as the voting-based framework evaluated in the modified Heidelberg approach, may help account for variability in tumor-derived cfDNA signal by allowing classifiers to abstain from low-confidence assignments, thereby reducing the risk of forced misclassification and supporting more cautious interpretation.

An important question underlying liquid biopsy-based classification is whether discriminatory methylation signatures identified in circulating cfDNA reflect tumor-associated methylation patterns preserved in tumor tissue, rather than merely technical or cohort-specific artifacts. To address this, we evaluated the LB-derived methylation signatures in an independent tumor tissue cohort profiled using the HumanMethylation450 array following cross-platform harmonization to the EPIC v1 feature space. The high classification accuracy achieved using these signatures in the independent tissue cohort supports the preservation of discriminatory tumor-associated methylation patterns across specimen types, cohorts, and array platforms (Figures 2A–2C). Together, these findings suggest that discriminatory tumor-associated methylation information is retained in circulating cfDNA despite attenuation of the tumor-derived signal by cfDNA admixture and variable tumor fraction.

This interpretation is consistent with previous studies demonstrating that circulating cfDNA retains tumor-associated DNA methylation patterns suitable for CNS tumor detection and classification [11, 18–20]. Although serum and plasma differ in sample preparation and background cfDNA composition, both specimen types have successfully supported methylation-based liquid biopsy approaches. Plasma-based cfMeDIP-seq studies demonstrated that methylation-enriched cfDNA fragments can detect and distinguish tumor types, including intracranial tumors, using machine-learning classifiers trained on differentially methylated regions [11, 17]. Complementary array-based studies using EPIC methylation profiling of serum and plasma similarly identified tumor-associated methylation signatures across gliomas, pituitary tumors, and meningiomas [18–20]. Collectively, these studies provide convergent evidence that tumor-associated methylation information can be recovered from circulating cfDNA across distinct analytical platforms and blood fractions.

Beyond classification performance, several complementary analyses provided biological context for the methylation patterns underlying the LB-derived signatures. Methylation-based deconvolution suggested increased CNS tumor-associated cfDNA contributions in patients with CNS tumors compared with healthy controls. The lower inferred CNS tumor-associated contributions in liquid biopsy samples relative to tumor tissue were consistent with attenuation of tumor-derived methylation signals within a predominantly hematopoietic cfDNA background (Figures 4A and 4B). Gene set enrichment analysis identified pathways related to oncogenic signaling, immune regulation, cell adhesion, and CNS structure and function among genes linked to the tumor class-specific methylation patterns underlying classifier development (Supplementary Figures 3-6). Notably, several shared pathways exhibited enrichment in opposite directions of differential methylation across tumor classes, suggesting that distinct tumor-associated methylation patterns involve overlapping biological pathways. Integrative methylation-expression analysis using ELMER identified candidate CpG-gene associations characterized by inverse methylation-expression relationships. Furthermore, genes linked to signature CpGs through ELMER were enriched for previously reported CNS tumor-associated differential expression. Collectively, these complementary analyses were intended to provide biological context for the methylation signals used for classification, but were not meant to establish comprehensive molecular characterization of the individual tumor types.

Several technical and biological factors are likely to influence the performance and future clinical implementation of methylation-based liquid biopsy classifiers. Differences between methylation array platforms (EPIC v1 versus EPIC v2) and specimen types (serum versus plasma) represent potential sources of technical variability. Although relatively high classification accuracy was maintained in the exploratory analyses incorporating these additional samples, larger studies will be required to establish cross-platform and cross-specimen reproducibility and determine the extent to which harmonization is necessary. More fundamentally, variability in tumor-derived cfDNA abundance represents an inherent constraint of blood-based LB diagnostics. Low tumor-derived cfDNA abundance can limit classification sensitivity [78] and necessitates careful interpretation of negative or low-confidence results. Although overall classification performance was high, sensitivity varied considerably across diagnostic categories. In the comprehensive 5-class model, specificity remained ≥0.95 across all groups, while sensitivity was high for controls, gliomas, and Other CNS Tumors but lower for meningiomas and pituitary tumors. The particularly low or absent sensitivity observed for several less prevalent tumor categories in the 6- and 7-class models further highlights the challenges of expanding diagnostic coverage in the context of limited sample representation and biological heterogeneity.

This study has several limitations. First, the discovery cohort was relatively modest in size and imbalanced across tumor classes because the selected entities reflected those most adequately represented in our institutional biobank. Differences in clinical characteristics across tumor classes, including age, WHO grade, and disease status at sample collection, may also contribute to the observed discriminatory methylation patterns. Larger multicenter cohorts will therefore be required to improve classification performance for less common tumor types and establish broader generalizability. Additionally, the incorporation of publicly available datasets into the comprehensive classification framework introduced potential heterogeneity in sample processing and data generation. Because dataset source was partially associated with diagnostic category, residual cohort-specific effects cannot be excluded. Second, although the discriminatory capacity of the LB-derived methylation signatures was demonstrated in an independent tissue cohort, the multiclass liquid biopsy classifier has not yet been evaluated in a fully independent blood-based cohort. Cross-platform evaluation was constrained by the limited number of EPIC v2 samples, and the exploratory cross-platform and cross-specimen analyses involved model retraining and batch correction of combined cohorts rather than independent evaluation of a fixed classifier. Consequently, these analyses do not establish platform or specimen interchangeability. Further clinical translation will require standardized pre-analytical and analytical workflows and turnaround times compatible with routine diagnostic decision-making. Third, the deconvolution analysis relied on publicly available reference methylomes, including cell line-derived CNS tumor references, which may not adequately represent the biological diversity of individual CNS tumor entities. The inferred relative contributions therefore provide indirect, reference-dependent estimates of cfDNA tissue of origin rather than direct measurements of circulating tumor DNA abundance and should be confirmed using orthogonal approaches, including cfDNA fragmentation-based analyses [13, 79]. Finally, biological interpretation relied on exploratory computational analyses, including pathway enrichment and ELMER, rather than matched transcriptomic profiling of the liquid biopsy cohort. Furthermore, because the independent methylation-expression datasets were tumor-type-specific, study source and tumor class were confounded, limiting the interpretation of cross-tumor methylation-expression associations. These analyses were intended to provide biological context for the discriminatory methylation patterns rather than establish mechanistic relationships. Accordingly, the inferred CpG-gene associations should be considered hypothesis-generating and warrant experimental validation. Addressing these limitations will be essential to establish the robustness, reproducibility, generalizability, and ultimately the clinical utility of methylation-based liquid biopsy classifiers for CNS tumors.

Despite these limitations, methylation-based liquid biopsy offers several potential advantages as a complement to tissue-based molecular profiling. Its minimally invasive nature enables repeated molecular assessment without serial biopsies or surgical intervention. Although the current cohort does not encompass the breadth of CNS and non-CNS conditions required for clinical early detection or diagnostic triage, the comprehensive classification framework provides a foundation for such applications as tumor representation expands. Circulating DNA methylation profiles may complement conventional diagnostic approaches by supporting CNS tumor classification, presurgical molecular characterization, and longitudinal disease monitoring [18, 80]. As demonstrated in our previous work, serial methylation profiling may also enable assessment of tumor progression and treatment response over time, including the distinction between true progression and pseudoprogression [18], highlighting the broader potential of liquid biopsy to support precision neuro-oncology.

## Conclusion

Overall, this study demonstrates that array-based DNA methylation profiling of serum-derived cfDNA supports multiclass classification of CNS tumors and identifies methylation signatures that retain their discriminatory value in independent tumor tissue. The comprehensive classification framework further illustrates the feasibility of incorporating non-CNS conditions and broader diagnostic categories while maintaining high overall classification performance. Together, these findings provide a foundation for the continued development of noninvasive molecular classification approaches for CNS tumors. With broader tumor representation, independent multicenter validation, and continued model refinement, methylation-based liquid biopsy classifiers have the potential to complement tissue-based diagnostics and broaden access to molecular classification in neuro-oncology.

## Supporting information

Supplementary text and supplementary images

## Acknowledgements

The authors are grateful to the HFH patients who consented to the usage of samples for research purposes. We thank Heather Mengel, Nicolette Bicknell, Kayla Cornelius and Lisa Scarpace for their research and clinical administrative support. H.N. and A.V.C. are supported by NIH R01CA270365 and internal funds from the Hermelin Brain Tumor Center and Henry Ford Hospital.

## Data Availability

Raw DNA methylation intensity files (Infinium MethylationEPIC Array; .idat) for most of the HBTC liquid biopsy samples analyzed in this study are publicly available through Mendeley Data under DOI 10.17632/zrc982rvjm.2. Additional samples included in the 4- and 6-class HBTC cohorts have not yet been deposited and are planned for a subsequent public data release. Publicly available DNA methylation and gene expression datasets used for classifier development, independent tissue evaluation, deconvolution, and integrative analyses were obtained from the Gene Expression Omnibus (GEO) under accession numbers GSE90496, GSE122126, GSE186381, GSE193208, GSE199173, GSE208758, GSE268584, GSE311578, GSE111428, GSE282216, GSE31848, GSE68379, GSE85938, GSE242991, GSE242992, GSE248471, GSE183647, and GSE183653, and from ArrayExpress under accession numbers E-MTAB-7762 and E-MTAB-7768. Details of these datasets and their respective analytical purposes are provided in Supplementary Table 1.

## Notes

https://data.mendeley.com/datasets/zrc982rvjm/2

### Competing Interest Statement

The authors have declared no competing interest.

