## Supplementary text and supplementary images for "Serum-Derived DNA Methylation-Based Liquid Biopsy Supports Classification Across Multiple Central Nervous System Tumor Types"

#### Exploratory Comparison of DNA Methylation Preprocessing Strategies

To determine whether the standard Illumina preprocessing workflow should be retained or replaced by an alternative approach, we compared three DNA methylation preprocessing strategies: direct calculation of beta values from uncorrected intensities, background and dye-bias correction using NOOB, and Illumina preprocessing as implemented in *minfi*. These strategies were evaluated using a simplified, non-voting implementation of the modified Heidelberg classifier. The simplified classifier was evaluated using stratified 3-fold cross-validation, with feature selection and model training performed on the training folds and predictions generated on the held-out fold. The comparison was performed using a four-class serum LB cohort comprising ependymal, glioma, meningioma, and Schwann cell tumors, rather than the primary four-class configuration containing pituitary tumors. The three configurations differed only in the *minfi* preprocessing procedure call. All subsequent processing and classifier construction steps were identical, and no ComBat batch correction was applied.

RF-based feature selection was performed on approximately 743,000 methylation probes partitioned into subsets of 10,000 probes. Within each partition, random forests containing 100 trees were used to rank probe importance, with 100 iterations performed to aggregate the rankings. Class imbalance was addressed by sampling up to 16 training samples per tumor class without replacement, retaining all available samples for classes with fewer than 16 samples. The 10,000 highest-ranked probes were selected to train a final random forest with 10,000 trees and `mtry` = 100. Performance was assessed using pooled predictions from the held-out folds. Unlike the main modified Heidelberg benchmark, this analysis used a single classifier for each training fold and did not include voting-based confidence thresholds or undetermined classifications.

#### Effect of DNA Methylation Preprocessing on the Simplified Heidelberg Benchmark

In the exploratory 3-fold cross-validation analysis, Illumina preprocessing yielded the highest classification accuracy of 0.795 (95% CI: 0.737–0.845; Cohen’s $\kappa = 0.680$). Classification using beta values calculated from uncorrected intensities achieved an accuracy of 0.756 (95% CI: 0.696–0.810; $\kappa = 0.620$), whereas NOOB-corrected beta values yielded an accuracy of 0.739 (95% CI: 0.678–0.794; $\kappa = 0.597$). These results indicated that the standard Illumina preprocessing workflow provided the highest classification accuracy among the three strategies evaluated, supporting its retention for the subsequent classifier analyses.

#### Influence of Training Sample Size, Feature Dimensionality and Model Complexity on Performance

Exploratory analyses in binary classification models showed that median Cohen’s $\kappa$ varied across combinations of predictor count and tree count, with high performance observed for several configurations using small predictor sets and no consistent improvement from increasing either parameter (**Supplementary Figure 1A**). In the glioma and meningioma analyses, $\kappa$ generally increased with the number of training samples in the positive class, although individual estimates fluctuated across training sizes and probe settings (**Supplementary Figure 1B**). Fitted trends suggested diminishing gains at larger training sizes, with some curves declining at the upper end of the evaluated range (**Supplementary Figure 1C**). These findings informed the use of 500 trees and 50 CpG IDs per class as fixed settings for subsequent multiclass analyses.

#### Liquid Biopsy Methylation Patterns Reflect Tumor Type-Specific Epigenetic Alterations

Differential DNA methylation patterns in LB samples were first examined in ependymal samples (**Supplementary Figure 2**). Briefly, we observed a distinct profile characterized by broad hypermethylation in relation to the other tumors. A large proportion of hypermethylated probes were located in promoter regions and enriched in CpG islands and shores.

Glioma tumors showed a predominance of probes with increased beta values, indicating relative hypermethylation in relation to other tumors. Hypermethylated probes were frequently located in enhancer regions and CpG shores and seas. Promoter-associated probes were less common, yet tended to be hypomethylated when differentially methylated.

Meningioma samples, in contrast, were dominated by probes with decreased beta values, reflecting widespread hypomethylation compared to non-meningiomas. These sites were distributed across both promoter and enhancer regions and occurred in a variety of CpG contexts, including islands, shores, and seas.

Pituitary tumors displayed a mixed methylation pattern. The hypermethylated probes were concentrated in promoter regions within CpG islands. In contrast, the hypomethylated probes were more frequently found in distal regions, particularly CpG seas.

### Supplementary Figure Legends

**Supplementary Figure 1. Random forest learning behavior across feature set size, model complexity (number of trees), and training sample size.** One-tumor-versus-rest binary random forest models were used to investigate the learning biases of the classifier on DNA methylation data and to determine how performance is influenced by feature dimensionality, number of trees, and available training samples. (**A**) Heatmap showing the median Cohen’s κ across the four binary tumor-versus-rest models as a function of the number of methylation probes selected in the signature and the number of trees in the random forest. (**B**) Raw Cohen’s κ values for the glioma-versus-rest and meningioma-versus-rest models across varying training sample sizes and feature set dimensions, with lines connecting the observed values for each minimum-probe setting. (**C**) The same data shown with fitted quadratic trendlines to illustrate the overall relationship between training sample size, feature set dimension, and classification performance.

**Supplementary Figure 2. Tumor-specific DNA methylation patterns across CNS tumor types.** Heatmaps show differential methylation beta values of tumor-specific CpG probes across four CNS tumor classes compared with non-matching tumor groups: (**A**) ependymal tumors – promoter-focused hypermethylation in CpG islands; (**B**) glioma – promoter-led hypomethylation in CpG islands and widespread enhancer-associated hypermethylation in distal locations; (**C**) meningioma – extensive hypomethylation across promoter and enhancer regions; (**D**) pituitary tumors – promoter hypermethylation in CpG islands and promoter and enhancer hypomethylation in distal regions. Rows represent CpG probes and columns represent samples. Colors indicate methylation levels (blue = hypomethylated, red = hypermethylated). Side annotations indicate CpG genomic context and regulatory features.

**Supplementary Figure 3.** Top 25 significantly enriched MSigDB C2 KEGG legacy pathways identified by fgsea for each tumor class using the complete ranked gene list derived from EPIC v1 CpGs mapped to promoter or enhancer regions in one-versus-rest comparisons. Genes associated with the LB signature CpGs were concentrated at the extremes of the ranked lists. Gene set size is indicated by bar length and enrichment significance by bar color ($-\log_{10}$(adj p-value)); pathway labels in blue indicate enrichment among genes linked to hypomethylated probes, whereas labels in red indicate enrichment among genes linked to hypermethylated probes.

**Supplementary Figure 4.** Top 25 significantly enriched MSigDB C5 GO Biological Process gene sets by fgsea for each tumor class, based on the complete ranked gene list derived from EPIC v1 CpGs mapped to promoter or enhancer regions in one-versus-rest comparisons.

**Supplementary Figure 5.** Top 25 significantly enriched MSigDB C5 GO Cellular Component gene sets by fgsea for each tumor class, based on the complete ranked gene list derived from EPIC v1 CpGs mapped to promoter or enhancer regions in one-versus-rest comparisons.

**Supplementary Figure 6.** Top 25 significantly enriched MSigDB C5 GO Molecular Function gene sets by fgsea for each tumor class, based on the complete ranked gene list derived from EPIC v1 CpGs mapped to promoter or enhancer regions in one-versus-rest comparisons.

**Supplementary Figure 7.** Top 25 significantly enriched MSigDB C2 KEGG legacy pathways identified by fgsea for each tumor class, based on the complete ranked gene list derived from EPIC v1 CpGs mapped to promoter or enhancer regions in tumor class versus healthy control comparisons.

**Supplementary Figure 8.** Top 25 significantly enriched MSigDB C5 GO Biological Process gene sets identified by fgsea for each tumor class, based on the complete ranked gene list derived from EPIC v1 CpGs mapped to promoter or enhancer regions in tumor class versus healthy control comparisons.

**Supplementary Figure 9.** Top 25 significantly enriched MSigDB C5 GO Cellular Component gene sets identified by fgsea for each tumor class, based on the complete ranked gene list derived from EPIC v1 CpGs mapped to promoter or enhancer regions in tumor class versus healthy control comparisons.

**Supplementary Figure 10.** Top 25 significantly enriched MSigDB C5 GO Molecular Function gene sets identified by fgsea for each tumor class, based on the complete ranked gene list derived from EPIC v1 CpGs mapped to promoter or enhancer regions in tumor class versus healthy control comparisons.

### Supplementary Table Legend

**Supplementary Table 1.** Overview of publicly available cohorts and external datasets used for model development, validation and integrative analyses.

**Supplementary Table 2. CpG methylation signatures for the four HBTC classification models**. Lists of CpG probes selected in repeat 1, fold 1 of the stratified 5-fold cross-validation for the 4-class and 6-class tumor-focused models and the 5-class and 7-class comprehensive models. These signatures were used to generate the corresponding PCA plots in Figure 1. Feature selection was repeated independently within each training fold for cross-validation performance evaluation. No additional filtering was performed to remove highly correlated CpG probes, as random forest classifiers are relatively robust to correlated predictors.

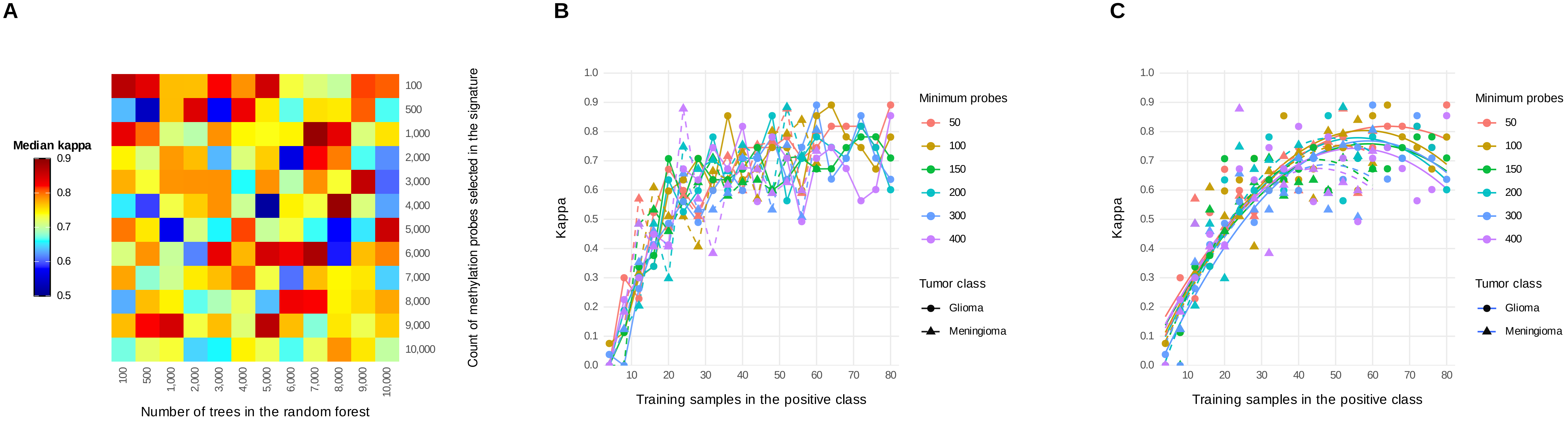

A
Median kappa
0.9
0.8
0.7
0.6
0.5
100
500
1,000
2,000
3,000
4,000
5,000
6,000
7,000
8,000
9,000
10,000
Count of methylation probes selected in the signature
100
500
1,000
2,000
3,000
4,000
5,000
6,000
7,000
8,000
9,000
10,000
Number of trees in the random forest
B
Kappa
1.0
0.9
0.8
0.7
0.6
0.5
0.4
0.3
0.2
0.1
0.0
10
20
30
40
50
60
70
80
Training samples in the positive class
Minimum probes
50
100
150
200
300
400
Tumor class
Glioma
Meningioma
C
Kappa
1.0
0.9
0.8
0.7
0.6
0.5
0.4
0.3
0.2
0.1
0.0
10
20
30
40
50
60
70
80
Training samples in the positive class
Minimum probes
50
100
150
200
300
400
Tumor class
Glioma
Meningioma

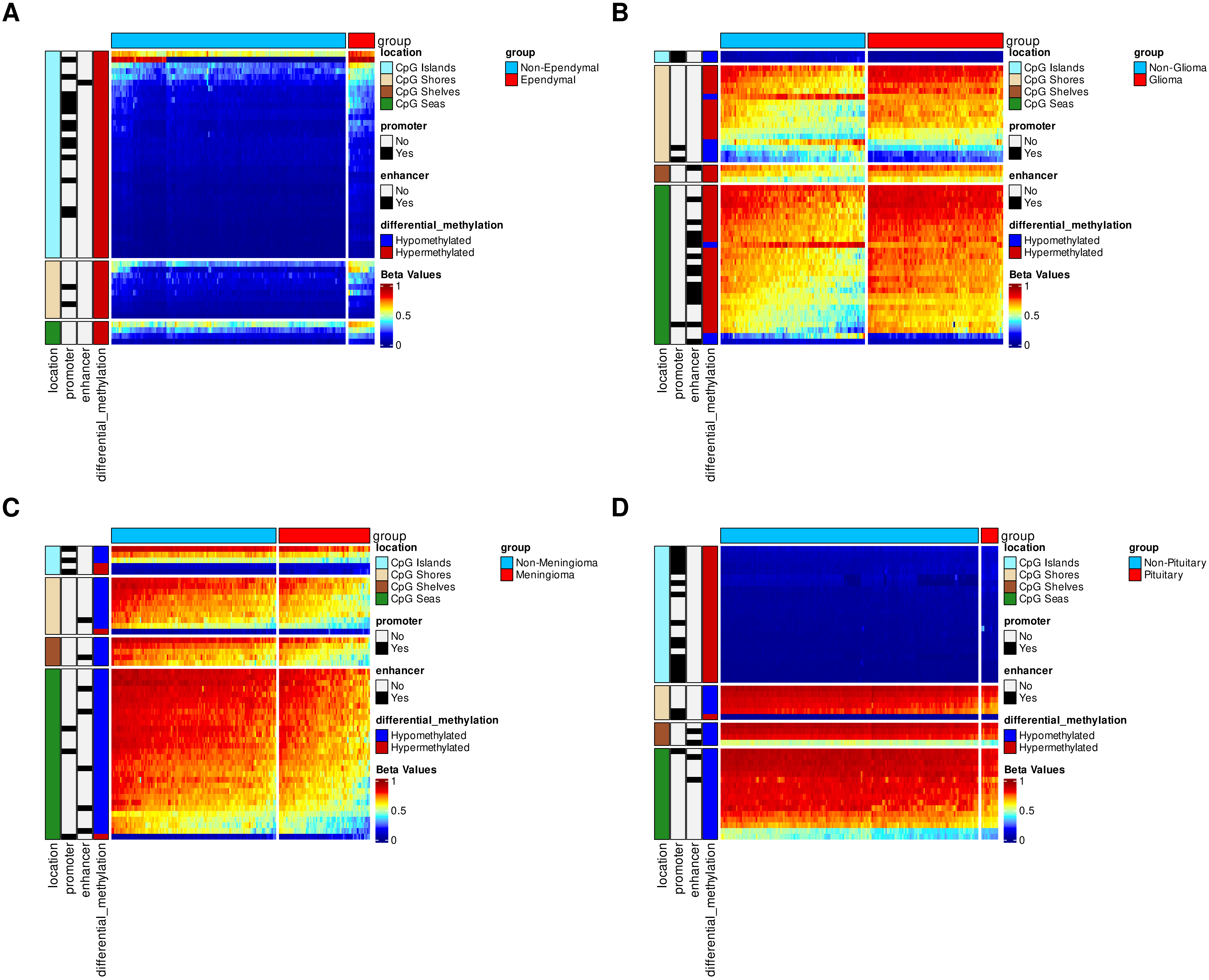

A
group
location
CpG Islands
CpG Shores
CpG Shelves
CpG Seas
promoter
No
Yes
enhancer
No
Yes
differential_methylation
Hypomethylated
Hypermethylated
Beta Values
1
0.5
0
group
Non-Ependymal
Ependymal
location
promoter
enhancer
differential_methylation
B
group
location
CpG Islands
CpG Shores
CpG Shelves
CpG Seas
promoter
No
Yes
enhancer
No
Yes
differential_methylation
Hypomethylated
Hypermethylated
Beta Values
1
0.5
0
group
Non-Glioma
Glioma
location
promoter
enhancer
differential_methylation
C
group
location
CpG Islands
CpG Shores
CpG Shelves
CpG Seas
promoter
No
Yes
enhancer
No
Yes
differential_methylation
Hypomethylated
Hypermethylated
Beta Values
1
0.5
0
group
Non-Meningioma
Meningioma
location
promoter
enhancer
differential_methylation
D
group
location
CpG Islands
CpG Shores
CpG Shelves
CpG Seas
promoter
No
Yes
enhancer
No
Yes
differential_methylation
Hypomethylated
Hypermethylated
Beta Values
1
0.5
0
group
Non-Pituitary
Pituitary
location
promoter
enhancer
differential_methylation

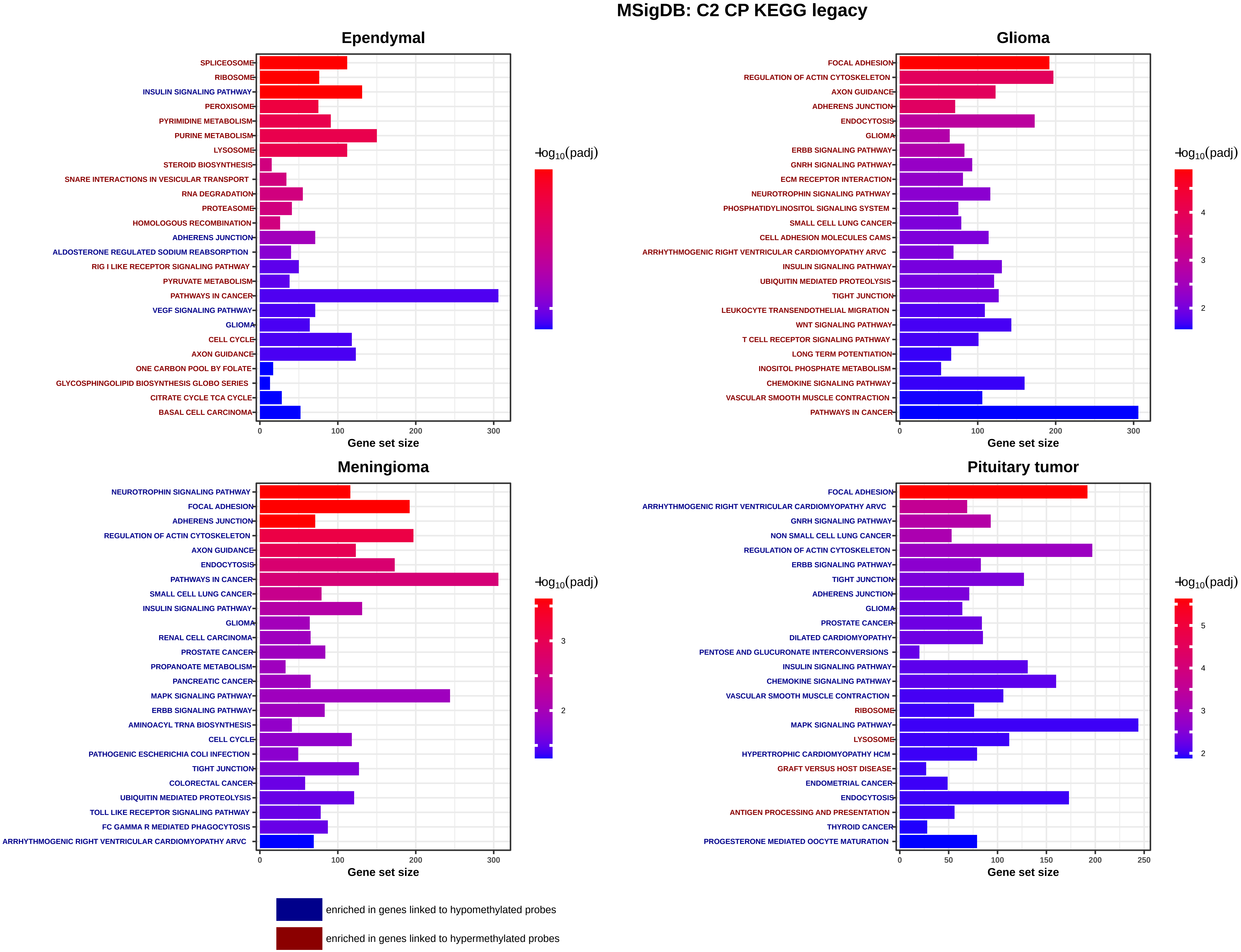

MSigDB: C2 CP KEGG legacy

Ependymal
SPLICEOSOME
RIBOSOME
INSULIN SIGNALING PATHWAY
PEROXISOME
PYRIMIDINE METABOLISM
PURINE METABOLISM
LYSOSOME
STEROID BIOSYNTHESIS
SNARE INTERACTIONS IN VESICULAR TRANSPORT
RNA DEGRADATION
PROTEASOME
HOMOLOGOUS RECOMBINATION
ADHERENS JUNCTION
ALDOSTERONE REGULATED SODIUM REABSORPTION
RIG I LIKE RECEPTOR SIGNALING PATHWAY
PYRUVATE METABOLISM
PATHWAYS IN CANCER
VEGF SIGNALING PATHWAY
GLIOMA
CELL CYCLE
AXON GUIDANCE
ONE CARBON POOL BY FOLATE
GLYCOSPHINGOLIPID BIOSYNTHESIS GLOBO SERIES
CITRATE CYCLE TCA CYCLE
BASAL CELL CARCINOMA
0 100 200 300
Gene set size
$-\log_{10}(\text{padj})$

Glioma
FOCAL ADHESION
REGULATION OF ACTIN CYTOSKELETON
AXON GUIDANCE
ADHERENS JUNCTION
ENDOCYTOSIS
GLIOMA
ERBB SIGNALING PATHWAY
GNRH SIGNALING PATHWAY
ECM RECEPTOR INTERACTION
NEUROTROPHIN SIGNALING PATHWAY
PHOSPHATIDYLINOSITOL SIGNALING SYSTEM
SMALL CELL LUNG CANCER
CELL ADHESION MOLECULES CAMS
ARRHYTHMOGENIC RIGHT VENTRICULAR CARDIOMYOPATHY ARVC
INSULIN SIGNALING PATHWAY
UBIQUITIN MEDIATED PROTEOLYSIS
TIGHT JUNCTION
LEUKOCYTE TRANSENDOTHELIAL MIGRATION
WNT SIGNALING PATHWAY
T CELL RECEPTOR SIGNALING PATHWAY
LONG TERM POTENTIATION
INOSITOL PHOSPHATE METABOLISM
CHEMOKINE SIGNALING PATHWAY
VASCULAR SMOOTH MUSCLE CONTRACTION
PATHWAYS IN CANCER
0 100 200 300
Gene set size
$-\log_{10}(\text{padj})$
4
3
2

Meningioma
NEUROTROPHIN SIGNALING PATHWAY
FOCAL ADHESION
ADHERENS JUNCTION
REGULATION OF ACTIN CYTOSKELETON
AXON GUIDANCE
ENDOCYTOSIS
PATHWAYS IN CANCER
SMALL CELL LUNG CANCER
INSULIN SIGNALING PATHWAY
GLIOMA
RENAL CELL CARCINOMA
PROSTATE CANCER
PROPANOATE METABOLISM
PANCREATIC CANCER
MAPK SIGNALING PATHWAY
ERBB SIGNALING PATHWAY
AMINOACYL TRNA BIOSYNTHESIS
CELL CYCLE
PATHOGENIC ESCHERICHIA COLI INFECTION
TIGHT JUNCTION
COLORECTAL CANCER
UBIQUITIN MEDIATED PROTEOLYSIS
TOLL LIKE RECEPTOR SIGNALING PATHWAY
FC GAMMA R MEDIATED PHAGOCYTOSIS
ARRHYTHMOGENIC RIGHT VENTRICULAR CARDIOMYOPATHY ARVC
0 100 200 300
Gene set size
$-\log_{10}(\text{padj})$
3
2

Pituitary tumor
FOCAL ADHESION
ARRHYTHMOGENIC RIGHT VENTRICULAR CARDIOMYOPATHY ARVC
GNRH SIGNALING PATHWAY
NON SMALL CELL LUNG CANCER
REGULATION OF ACTIN CYTOSKELETON
ERBB SIGNALING PATHWAY
TIGHT JUNCTION
ADHERENS JUNCTION
GLIOMA
PROSTATE CANCER
DILATED CARDIOMYOPATHY
PENTOSE AND GLUCURONATE INTERCONVERSIONS
INSULIN SIGNALING PATHWAY
CHEMOKINE SIGNALING PATHWAY
VASCULAR SMOOTH MUSCLE CONTRACTION
RIBOSOME
MAPK SIGNALING PATHWAY
LYSOSOME
HYPERTROPHIC CARDIOMYOPATHY HCM
GRAFT VERSUS HOST DISEASE
ENDOMETRIAL CANCER
ENDOCYTOSIS
ANTIGEN PROCESSING AND PRESENTATION
THYROID CANCER
PROGESTERONE MEDIATED OOCYTE MATURATION
0 50 100 150 200 250
Gene set size
$-\log_{10}(\text{padj})$
5
4
3
2

enriched in genes linked to hypomethylated probes
enriched in genes linked to hypermethylated probes

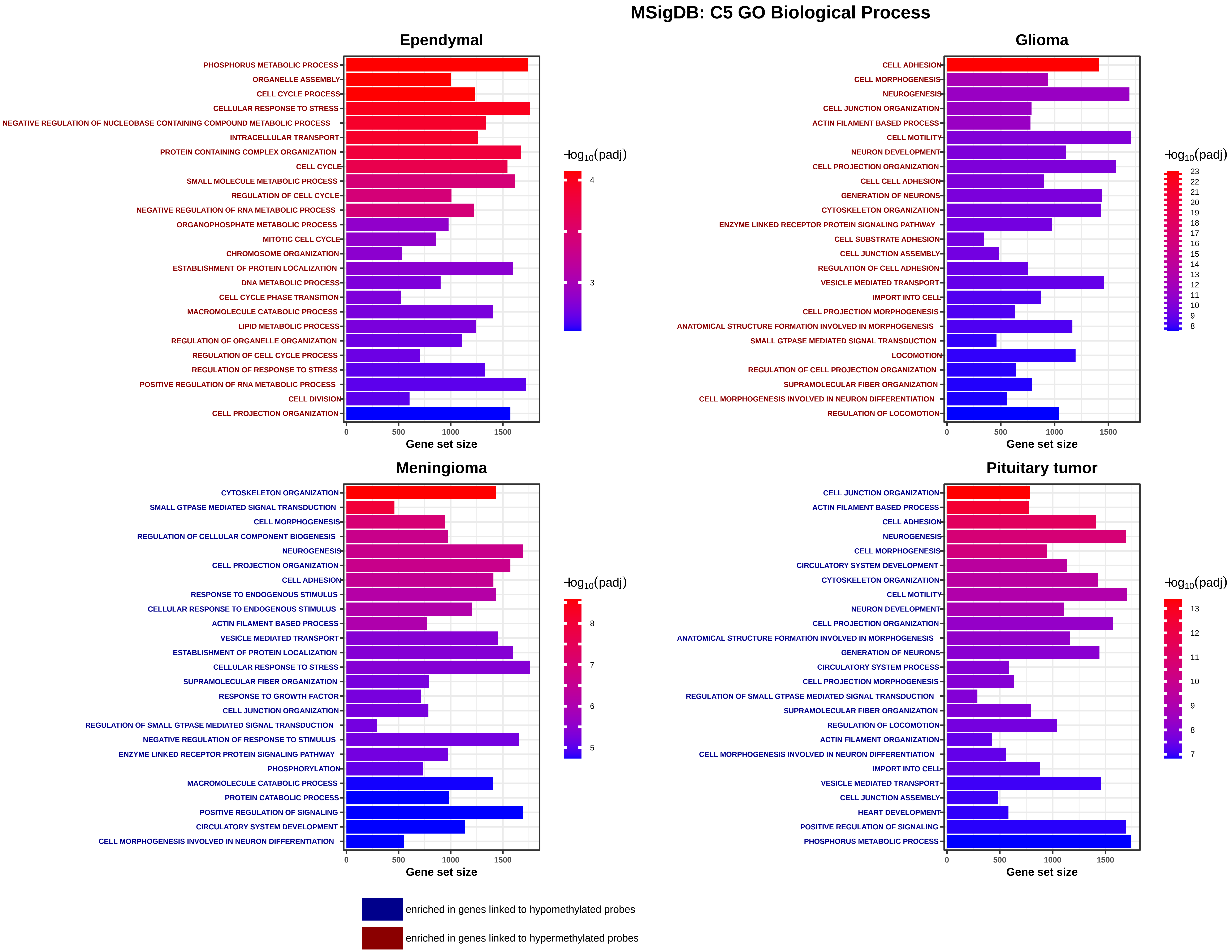

MSigDB: C5 GO Biological Process

Ependymal
PHOSPHORUS METABOLIC PROCESS
ORGANELLE ASSEMBLY
CELL CYCLE PROCESS
CELLULAR RESPONSE TO STRESS
NEGATIVE REGULATION OF NUCLEOBASE CONTAINING COMPOUND METABOLIC PROCESS
INTRACELLULAR TRANSPORT
PROTEIN CONTAINING COMPLEX ORGANIZATION
CELL CYCLE
SMALL MOLECULE METABOLIC PROCESS
REGULATION OF CELL CYCLE
NEGATIVE REGULATION OF RNA METABOLIC PROCESS
ORGANOPHOSPHATE METABOLIC PROCESS
MITOTIC CELL CYCLE
CHROMOSOME ORGANIZATION
ESTABLISHMENT OF PROTEIN LOCALIZATION
DNA METABOLIC PROCESS
CELL CYCLE PHASE TRANSITION
MACROMOLECULE CATABOLIC PROCESS
LIPID METABOLIC PROCESS
REGULATION OF ORGANELLE ORGANIZATION
REGULATION OF CELL CYCLE PROCESS
REGULATION OF RESPONSE TO STRESS
POSITIVE REGULATION OF RNA METABOLIC PROCESS
CELL DIVISION
CELL PROJECTION ORGANIZATION
0 500 1000 1500
Gene set size
$-\log_{10}(\text{padj})$
4
3

Glioma
CELL ADHESION
CELL MORPHOGENESIS
NEUROGENESIS
CELL JUNCTION ORGANIZATION
ACTIN FILAMENT BASED PROCESS
CELL MOTILITY
NEURON DEVELOPMENT
CELL PROJECTION ORGANIZATION
CELL CELL ADHESION
GENERATION OF NEURONS
CYTOSKELETON ORGANIZATION
ENZYME LINKED RECEPTOR PROTEIN SIGNALING PATHWAY
CELL SUBSTRATE ADHESION
CELL JUNCTION ASSEMBLY
REGULATION OF CELL ADHESION
VESICLE MEDIATED TRANSPORT
IMPORT INTO CELL
CELL PROJECTION MORPHOGENESIS
ANATOMICAL STRUCTURE FORMATION INVOLVED IN MORPHOGENESIS
SMALL GTPASE MEDIATED SIGNAL TRANSDUCTION
LOCOMOTION
REGULATION OF CELL PROJECTION ORGANIZATION
SUPRAMOLECULAR FIBER ORGANIZATION
CELL MORPHOGENESIS INVOLVED IN NEURON DIFFERENTIATION
REGULATION OF LOCOMOTION
0 500 1000 1500
Gene set size
$-\log_{10}(\text{padj})$
23
22
21
20
19
18
17
16
15
14
13
12
11
10
9
8

Meningioma
CYTOSKELETON ORGANIZATION
SMALL GTPASE MEDIATED SIGNAL TRANSDUCTION
CELL MORPHOGENESIS
REGULATION OF CELLULAR COMPONENT BIOGENESIS
NEUROGENESIS
CELL PROJECTION ORGANIZATION
CELL ADHESION
RESPONSE TO ENDOGENOUS STIMULUS
CELLULAR RESPONSE TO ENDOGENOUS STIMULUS
ACTIN FILAMENT BASED PROCESS
VESICLE MEDIATED TRANSPORT
ESTABLISHMENT OF PROTEIN LOCALIZATION
CELLULAR RESPONSE TO STRESS
SUPRAMOLECULAR FIBER ORGANIZATION
RESPONSE TO GROWTH FACTOR
CELL JUNCTION ORGANIZATION
REGULATION OF SMALL GTPASE MEDIATED SIGNAL TRANSDUCTION
NEGATIVE REGULATION OF RESPONSE TO STIMULUS
ENZYME LINKED RECEPTOR PROTEIN SIGNALING PATHWAY
PHOSPHORYLATION
MACROMOLECULE CATABOLIC PROCESS
PROTEIN CATABOLIC PROCESS
POSITIVE REGULATION OF SIGNALING
CIRCULATORY SYSTEM DEVELOPMENT
CELL MORPHOGENESIS INVOLVED IN NEURON DIFFERENTIATION
0 500 1000 1500
Gene set size
$-\log_{10}(\text{padj})$
8
7
6
5

Pituitary tumor
CELL JUNCTION ORGANIZATION
ACTIN FILAMENT BASED PROCESS
CELL ADHESION
NEUROGENESIS
CELL MORPHOGENESIS
CIRCULATORY SYSTEM DEVELOPMENT
CYTOSKELETON ORGANIZATION
CELL MOTILITY
NEURON DEVELOPMENT
CELL PROJECTION ORGANIZATION
ANATOMICAL STRUCTURE FORMATION INVOLVED IN MORPHOGENESIS
GENERATION OF NEURONS
CIRCULATORY SYSTEM PROCESS
CELL PROJECTION MORPHOGENESIS
REGULATION OF SMALL GTPASE MEDIATED SIGNAL TRANSDUCTION
SUPRAMOLECULAR FIBER ORGANIZATION
REGULATION OF LOCOMOTION
ACTIN FILAMENT ORGANIZATION
CELL MORPHOGENESIS INVOLVED IN NEURON DIFFERENTIATION
IMPORT INTO CELL
VESICLE MEDIATED TRANSPORT
CELL JUNCTION ASSEMBLY
HEART DEVELOPMENT
POSITIVE REGULATION OF SIGNALING
PHOSPHORUS METABOLIC PROCESS
0 500 1000 1500
Gene set size
$-\log_{10}(\text{padj})$
13
12
11
10
9
8
7

enriched in genes linked to hypomethylated probes
enriched in genes linked to hypermethylated probes

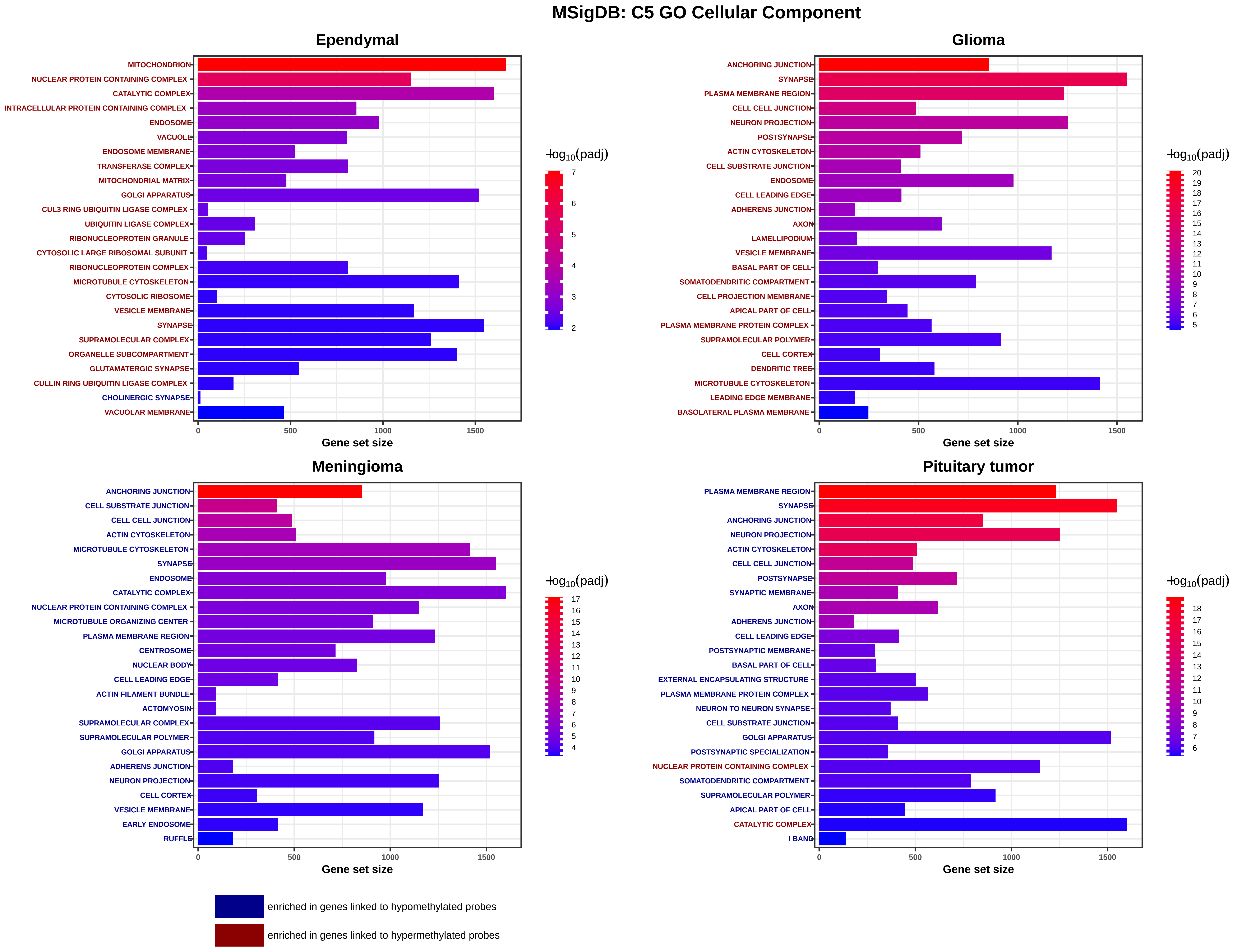

MSigDB: C5 GO Cellular Component

Ependymal
MITOCHONDRION
NUCLEAR PROTEIN CONTAINING COMPLEX
CATALYTIC COMPLEX
INTRACELLULAR PROTEIN CONTAINING COMPLEX
ENDOSOME
VACUOLE
ENDOSOME MEMBRANE
TRANSFERASE COMPLEX
MITOCHONDRIAL MATRIX
GOLGI APPARATUS
CUL3 RING UBIQUITIN LIGASE COMPLEX
UBIQUITIN LIGASE COMPLEX
RIBONUCLEOPROTEIN GRANULE
CYTOSOLIC LARGE RIBOSOMAL SUBUNIT
RIBONUCLEOPROTEIN COMPLEX
MICROTUBULE CYTOSKELETON
CYTOSOLIC RIBOSOME
VESICLE MEMBRANE
SYNAPSE
SUPRAMOLECULAR COMPLEX
ORGANELLE SUBCOMPARTMENT
GLUTAMATERGIC SYNAPSE
CULLIN RING UBIQUITIN LIGASE COMPLEX
CHOLINERGIC SYNAPSE
VACUOLAR MEMBRANE
0 500 1000 1500
Gene set size
$-\log_{10}(padj)$
7 6 5 4 3 2

Glioma
ANCHORING JUNCTION
SYNAPSE
PLASMA MEMBRANE REGION
CELL CELL JUNCTION
NEURON PROJECTION
POSTSYNAPSE
ACTIN CYTOSKELETON
CELL SUBSTRATE JUNCTION
ENDOSOME
CELL LEADING EDGE
ADHERENS JUNCTION
AXON
LAMELLIPODIUM
VESICLE MEMBRANE
BASAL PART OF CELL
SOMATODENDRITIC COMPARTMENT
CELL PROJECTION MEMBRANE
APICAL PART OF CELL
PLASMA MEMBRANE PROTEIN COMPLEX
SUPRAMOLECULAR POLYMER
CELL CORTEX
DENDRITIC TREE
MICROTUBULE CYTOSKELETON
LEADING EDGE MEMBRANE
BASOLATERAL PLASMA MEMBRANE
0 500 1000 1500
Gene set size
$-\log_{10}(padj)$
20 19 18 17 16 15 14 13 12 11 10 9 8 7 6 5

Meningioma
ANCHORING JUNCTION
CELL SUBSTRATE JUNCTION
CELL CELL JUNCTION
ACTIN CYTOSKELETON
MICROTUBULE CYTOSKELETON
SYNAPSE
ENDOSOME
CATALYTIC COMPLEX
NUCLEAR PROTEIN CONTAINING COMPLEX
MICROTUBULE ORGANIZING CENTER
PLASMA MEMBRANE REGION
CENTROSOME
NUCLEAR BODY
CELL LEADING EDGE
ACTIN FILAMENT BUNDLE
ACTOMYOSIN
SUPRAMOLECULAR COMPLEX
SUPRAMOLECULAR POLYMER
GOLGI APPARATUS
ADHERENS JUNCTION
NEURON PROJECTION
CELL CORTEX
VESICLE MEMBRANE
EARLY ENDOSOME
RUFFLE
0 500 1000 1500
Gene set size
$-\log_{10}(padj)$
17 16 15 14 13 12 11 10 9 8 7 6 5 4

Pituitary tumor
PLASMA MEMBRANE REGION
SYNAPSE
ANCHORING JUNCTION
NEURON PROJECTION
ACTIN CYTOSKELETON
CELL CELL JUNCTION
POSTSYNAPSE
SYNAPTIC MEMBRANE
AXON
ADHERENS JUNCTION
CELL LEADING EDGE
POSTSYNAPTIC MEMBRANE
BASAL PART OF CELL
EXTERNAL ENCAPSULATING STRUCTURE
PLASMA MEMBRANE PROTEIN COMPLEX
NEURON TO NEURON SYNAPSE
CELL SUBSTRATE JUNCTION
GOLGI APPARATUS
POSTSYNAPTIC SPECIALIZATION
NUCLEAR PROTEIN CONTAINING COMPLEX
SOMATODENDRITIC COMPARTMENT
SUPRAMOLECULAR POLYMER
APICAL PART OF CELL
CATALYTIC COMPLEX
I BAND
0 500 1000 1500
Gene set size
$-\log_{10}(padj)$
18 17 16 15 14 13 12 11 10 9 8 7 6

enriched in genes linked to hypomethylated probes
enriched in genes linked to hypermethylated probes

### MSigDB: C5 GO Molecular Function

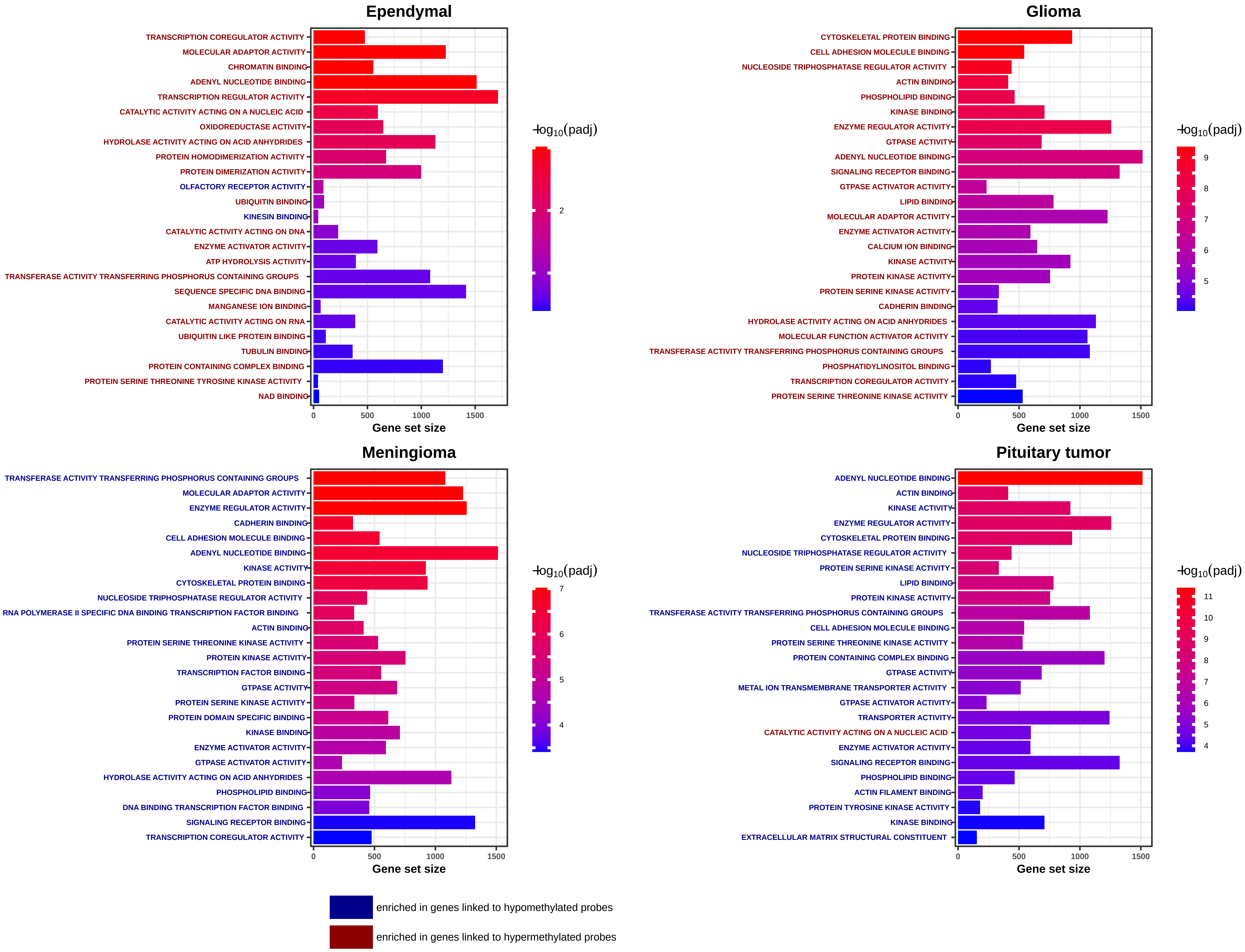

### MSigDB: C2 CP KEGG legacy

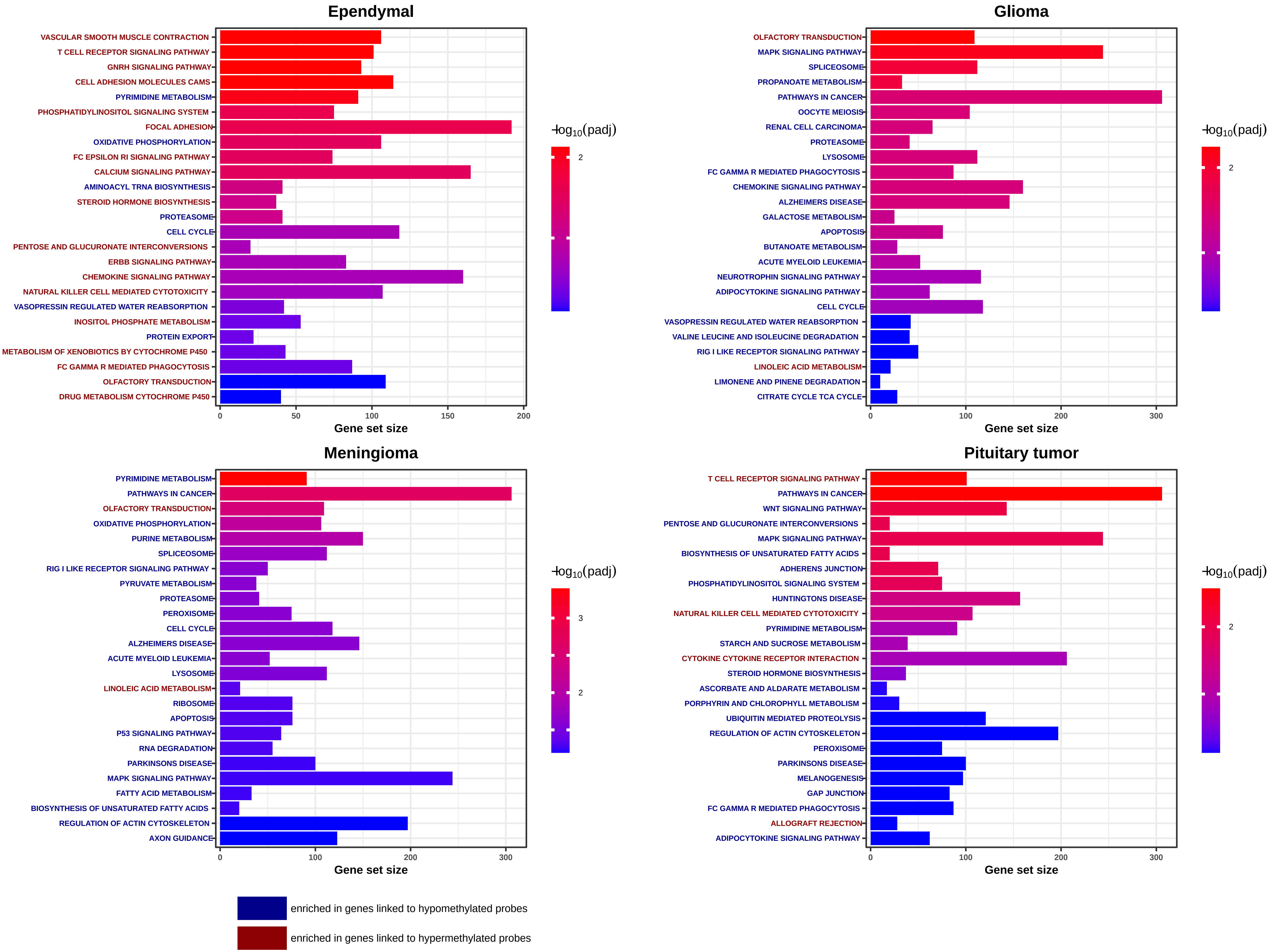

### MSigDB: C5 GO Biological Process

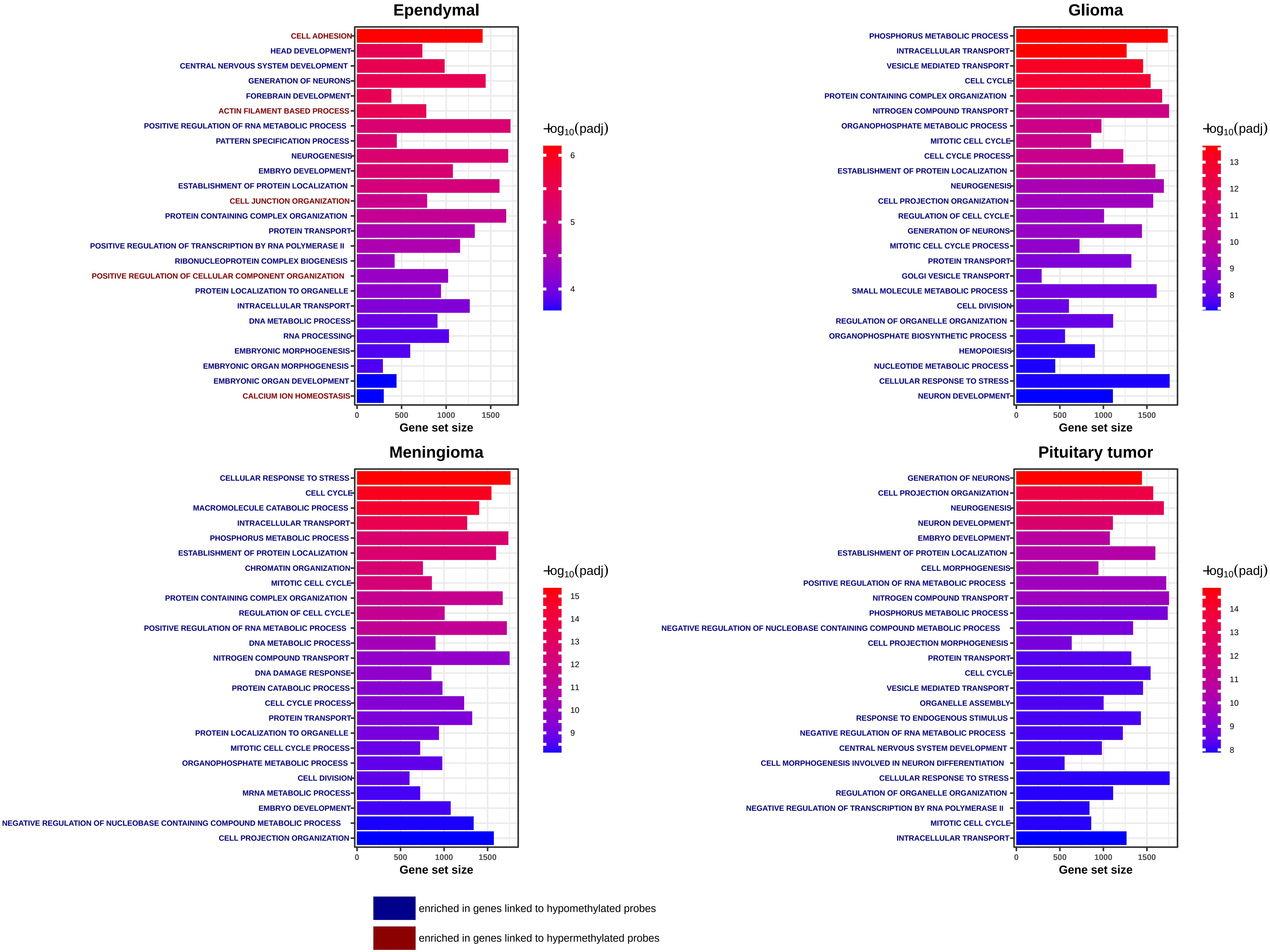

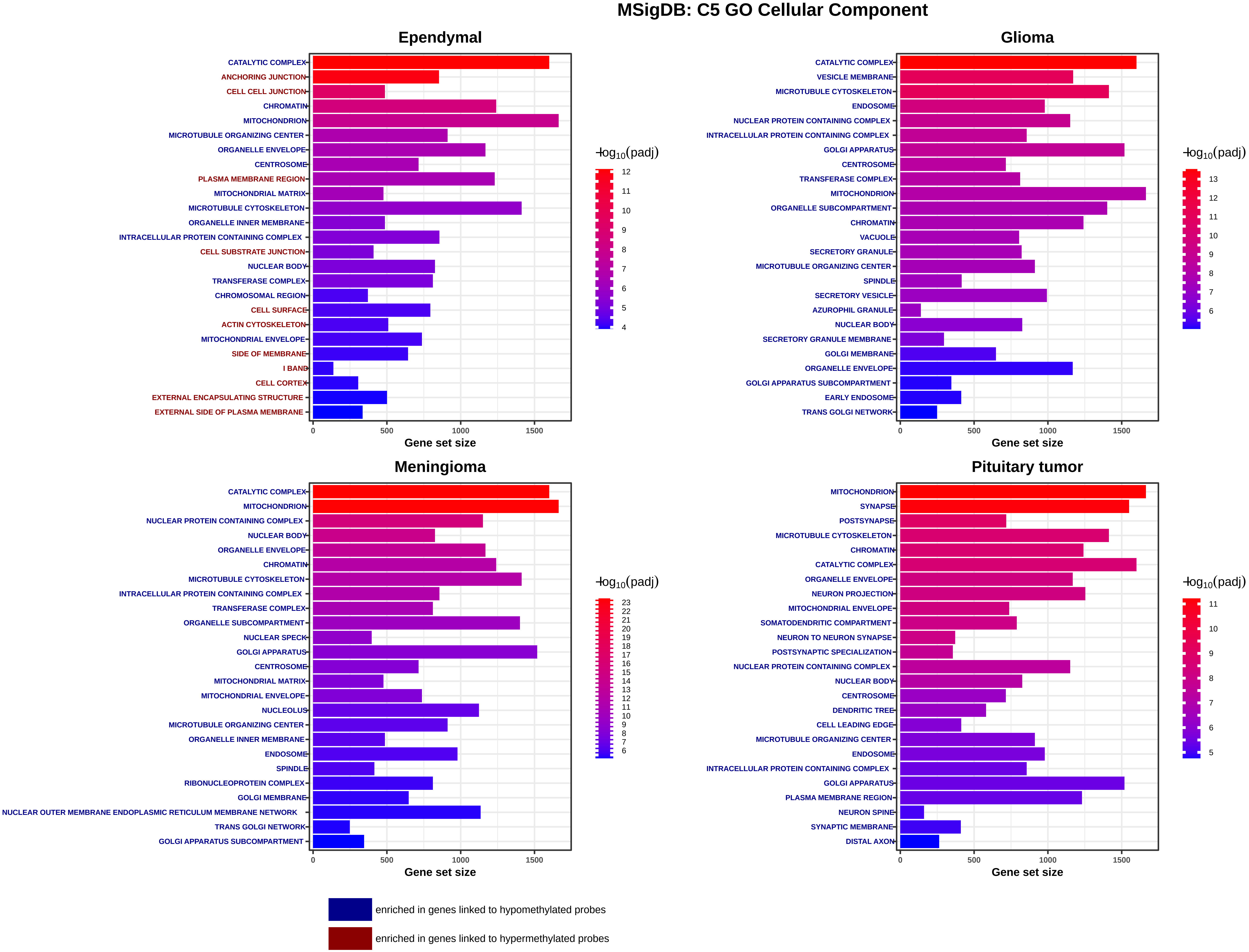

MSigDB: C5 GO Cellular Component

Ependymal
CATALYTIC COMPLEX
ANCHORING JUNCTION
CELL CELL JUNCTION
CHROMATIN
MITOCHONDRION
MICROTUBULE ORGANIZING CENTER
ORGANELLE ENVELOPE
CENTROSOME
PLASMA MEMBRANE REGION
MITOCHONDRIAL MATRIX
MICROTUBULE CYTOSKELETON
ORGANELLE INNER MEMBRANE
INTRACELLULAR PROTEIN CONTAINING COMPLEX
CELL SUBSTRATE JUNCTION
NUCLEAR BODY
TRANSFERASE COMPLEX
CHROMOSOMAL REGION
CELL SURFACE
ACTIN CYTOSKELETON
MITOCHONDRIAL ENVELOPE
SIDE OF MEMBRANE
I BAND
CELL CORTEX
EXTERNAL ENCAPSULATING STRUCTURE
EXTERNAL SIDE OF PLASMA MEMBRANE
0 500 1000 1500
Gene set size
$-\log_{10}(\text{padj})$
12 11 10 9 8 7 6 5 4

Glioma
CATALYTIC COMPLEX
VESICLE MEMBRANE
MICROTUBULE CYTOSKELETON
ENDOSOME
NUCLEAR PROTEIN CONTAINING COMPLEX
INTRACELLULAR PROTEIN CONTAINING COMPLEX
GOLGI APPARATUS
CENTROSOME
TRANSFERASE COMPLEX
MITOCHONDRION
ORGANELLE SUBCOMPARTMENT
CHROMATIN
VACUOLE
SECRETORY GRANULE
MICROTUBULE ORGANIZING CENTER
SPINDLE
SECRETORY VESICLE
AZUROPHIL GRANULE
NUCLEAR BODY
SECRETORY GRANULE MEMBRANE
GOLGI MEMBRANE
ORGANELLE ENVELOPE
GOLGI APPARATUS SUBCOMPARTMENT
EARLY ENDOSOME
TRANS GOLGI NETWORK
0 500 1000 1500
Gene set size
$-\log_{10}(\text{padj})$
13 12 11 10 9 8 7 6

Meningioma
CATALYTIC COMPLEX
MITOCHONDRION
NUCLEAR PROTEIN CONTAINING COMPLEX
NUCLEAR BODY
ORGANELLE ENVELOPE
CHROMATIN
MICROTUBULE CYTOSKELETON
INTRACELLULAR PROTEIN CONTAINING COMPLEX
TRANSFERASE COMPLEX
ORGANELLE SUBCOMPARTMENT
NUCLEAR SPECK
GOLGI APPARATUS
CENTROSOME
MITOCHONDRIAL MATRIX
MITOCHONDRIAL ENVELOPE
NUCLEOLUS
MICROTUBULE ORGANIZING CENTER
ORGANELLE INNER MEMBRANE
ENDOSOME
SPINDLE
RIBONUCLEOPROTEIN COMPLEX
GOLGI MEMBRANE
NUCLEAR OUTER MEMBRANE ENDOPLASMIC RETICULUM MEMBRANE NETWORK
TRANS GOLGI NETWORK
GOLGI APPARATUS SUBCOMPARTMENT
0 500 1000 1500
Gene set size
$-\log_{10}(\text{padj})$
23 22 21 20 19 18 17 16 15 14 13 12 11 10 9 8 7 6

Pituitary tumor
MITOCHONDRION
SYNAPSE
POSTSYNAPSE
MICROTUBULE CYTOSKELETON
CHROMATIN
CATALYTIC COMPLEX
ORGANELLE ENVELOPE
NEURON PROJECTION
MITOCHONDRIAL ENVELOPE
SOMATODENDRITIC COMPARTMENT
NEURON TO NEURON SYNAPSE
POSTSYNAPTIC SPECIALIZATION
NUCLEAR PROTEIN CONTAINING COMPLEX
NUCLEAR BODY
CENTROSOME
DENDRITIC TREE
CELL LEADING EDGE
MICROTUBULE ORGANIZING CENTER
ENDOSOME
INTRACELLULAR PROTEIN CONTAINING COMPLEX
GOLGI APPARATUS
PLASMA MEMBRANE REGION
NEURON SPINE
SYNAPTIC MEMBRANE
DISTAL AXON
0 500 1000 1500
Gene set size
$-\log_{10}(\text{padj})$
11 10 9 8 7 6 5

enriched in genes linked to hypomethylated probes
enriched in genes linked to hypermethylated probes

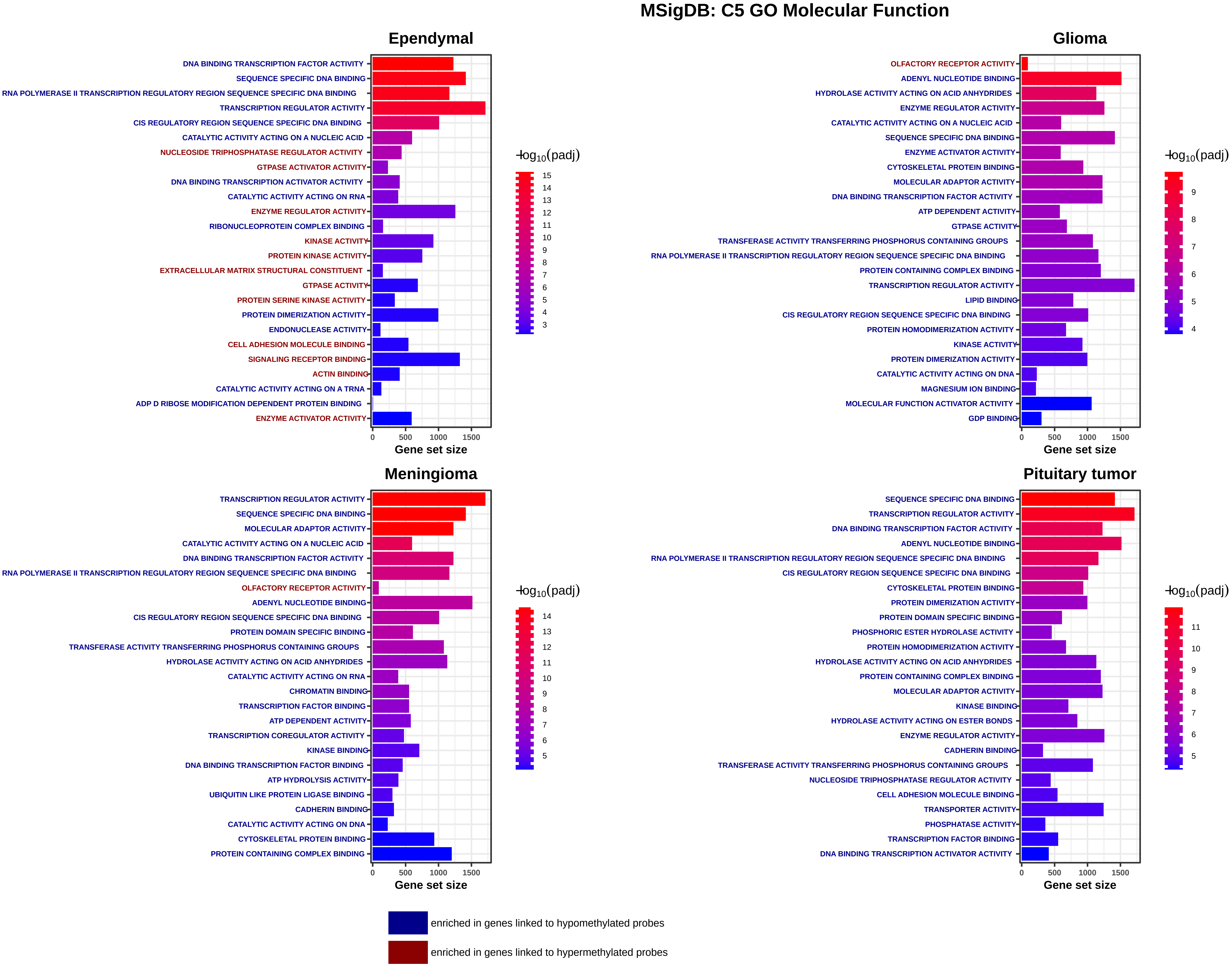

MSigDB: C5 GO Molecular Function

Ependymal
DNA BINDING TRANSCRIPTION FACTOR ACTIVITY
SEQUENCE SPECIFIC DNA BINDING
RNA POLYMERASE II TRANSCRIPTION REGULATORY REGION SEQUENCE SPECIFIC DNA BINDING
TRANSCRIPTION REGULATOR ACTIVITY
CIS REGULATORY REGION SEQUENCE SPECIFIC DNA BINDING
CATALYTIC ACTIVITY ACTING ON A NUCLEIC ACID
NUCLEOSIDE TRIPHOSPHATASE REGULATOR ACTIVITY
GTPASE ACTIVATOR ACTIVITY
DNA BINDING TRANSCRIPTION ACTIVATOR ACTIVITY
CATALYTIC ACTIVITY ACTING ON RNA
ENZYME REGULATOR ACTIVITY
RIBONUCLEOPROTEIN COMPLEX BINDING
KINASE ACTIVITY
PROTEIN KINASE ACTIVITY
EXTRACELLULAR MATRIX STRUCTURAL CONSTITUENT
GTPASE ACTIVITY
PROTEIN SERINE KINASE ACTIVITY
PROTEIN DIMERIZATION ACTIVITY
ENDONUCLEASE ACTIVITY
CELL ADHESION MOLECULE BINDING
SIGNALING RECEPTOR BINDING
ACTIN BINDING
CATALYTIC ACTIVITY ACTING ON A TRNA
ADP D RIBOSE MODIFICATION DEPENDENT PROTEIN BINDING
ENZYME ACTIVATOR ACTIVITY
0 500 1000 1500
Gene set size
$-\log_{10}(\text{padj})$
15 14 13 12 11 10 9 8 7 6 5 4 3

Glioma
OLFACTORY RECEPTOR ACTIVITY
ADENYL NUCLEOTIDE BINDING
HYDROLASE ACTIVITY ACTING ON ACID ANHYDRIDES
ENZYME REGULATOR ACTIVITY
CATALYTIC ACTIVITY ACTING ON A NUCLEIC ACID
SEQUENCE SPECIFIC DNA BINDING
ENZYME ACTIVATOR ACTIVITY
CYTOSKELETAL PROTEIN BINDING
MOLECULAR ADAPTOR ACTIVITY
DNA BINDING TRANSCRIPTION FACTOR ACTIVITY
ATP DEPENDENT ACTIVITY
GTPASE ACTIVITY
TRANSFERASE ACTIVITY TRANSFERRING PHOSPHORUS CONTAINING GROUPS
RNA POLYMERASE II TRANSCRIPTION REGULATORY REGION SEQUENCE SPECIFIC DNA BINDING
PROTEIN CONTAINING COMPLEX BINDING
TRANSCRIPTION REGULATOR ACTIVITY
LIPID BINDING
CIS REGULATORY REGION SEQUENCE SPECIFIC DNA BINDING
PROTEIN HOMODIMERIZATION ACTIVITY
KINASE ACTIVITY
PROTEIN DIMERIZATION ACTIVITY
CATALYTIC ACTIVITY ACTING ON DNA
MAGNESIUM ION BINDING
MOLECULAR FUNCTION ACTIVATOR ACTIVITY
GDP BINDING
0 500 1000 1500
Gene set size
$-\log_{10}(\text{padj})$
9 8 7 6 5 4

Meningioma
TRANSCRIPTION REGULATOR ACTIVITY
SEQUENCE SPECIFIC DNA BINDING
MOLECULAR ADAPTOR ACTIVITY
CATALYTIC ACTIVITY ACTING ON A NUCLEIC ACID
DNA BINDING TRANSCRIPTION FACTOR ACTIVITY
RNA POLYMERASE II TRANSCRIPTION REGULATORY REGION SEQUENCE SPECIFIC DNA BINDING
OLFACTORY RECEPTOR ACTIVITY
ADENYL NUCLEOTIDE BINDING
CIS REGULATORY REGION SEQUENCE SPECIFIC DNA BINDING
PROTEIN DOMAIN SPECIFIC BINDING
TRANSFERASE ACTIVITY TRANSFERRING PHOSPHORUS CONTAINING GROUPS
HYDROLASE ACTIVITY ACTING ON ACID ANHYDRIDES
CATALYTIC ACTIVITY ACTING ON RNA
CHROMATIN BINDING
TRANSCRIPTION FACTOR BINDING
ATP DEPENDENT ACTIVITY
TRANSCRIPTION COREGULATOR ACTIVITY
KINASE BINDING
DNA BINDING TRANSCRIPTION FACTOR BINDING
ATP HYDROLYSIS ACTIVITY
UBIQUITIN LIKE PROTEIN LIGASE BINDING
CADHERIN BINDING
CATALYTIC ACTIVITY ACTING ON DNA
CYTOSKELETAL PROTEIN BINDING
PROTEIN CONTAINING COMPLEX BINDING
0 500 1000 1500
Gene set size
$-\log_{10}(\text{padj})$
14 13 12 11 10 9 8 7 6 5

Pituitary tumor
SEQUENCE SPECIFIC DNA BINDING
TRANSCRIPTION REGULATOR ACTIVITY
DNA BINDING TRANSCRIPTION FACTOR ACTIVITY
ADENYL NUCLEOTIDE BINDING
RNA POLYMERASE II TRANSCRIPTION REGULATORY REGION SEQUENCE SPECIFIC DNA BINDING
CIS REGULATORY REGION SEQUENCE SPECIFIC DNA BINDING
CYTOSKELETAL PROTEIN BINDING
PROTEIN DIMERIZATION ACTIVITY
PROTEIN DOMAIN SPECIFIC BINDING
PHOSPHORIC ESTER HYDROLASE ACTIVITY
PROTEIN HOMODIMERIZATION ACTIVITY
HYDROLASE ACTIVITY ACTING ON ACID ANHYDRIDES
PROTEIN CONTAINING COMPLEX BINDING
MOLECULAR ADAPTOR ACTIVITY
KINASE BINDING
HYDROLASE ACTIVITY ACTING ON ESTER BONDS
ENZYME REGULATOR ACTIVITY
CADHERIN BINDING
TRANSFERASE ACTIVITY TRANSFERRING PHOSPHORUS CONTAINING GROUPS
NUCLEOSIDE TRIPHOSPHATASE REGULATOR ACTIVITY
CELL ADHESION MOLECULE BINDING
TRANSPORTER ACTIVITY
PHOSPHATASE ACTIVITY
TRANSCRIPTION FACTOR BINDING
DNA BINDING TRANSCRIPTION ACTIVATOR ACTIVITY
0 500 1000 1500
Gene set size
$-\log_{10}(\text{padj})$
11 10 9 8 7 6 5

enriched in genes linked to hypomethylated probes
enriched in genes linked to hypermethylated probes
